# GRNBench: from raw counts to held-out evaluation of gene regulatory network inference in single-cell RNA-seq

**DOI:** 10.64898/2026.12.07.771939

**Authors:** Gabriele Bambini, Lorenzo De Santis, Luca Mascaro, Alessandra Ragni, Andrea Tangherloni

**Affiliations:** Department of Computing Sciences, Bocconi University; Department of Biomedical Sciences, Humanitas University; University of Pavia; Bocconi Institute for Data Science and Analytics, Bocconi University

## Abstract

Benchmarks of gene regulatory network inference from single-cell RNA sequencing differ in how they process the data, use reference interactions and summarize accuracy. GRNBench is an open-source framework that makes these choices reproducible from raw counts to network evaluation. It builds preprocessing pipelines from an evidence-graded knowledge base, gives all methods the same inputs and scores them on reference interactions held out from pipeline selection. Across six preregistered experiments on 159 public datasets, agreement with CollecTRI varied widely across datasets. In a non-blind comparison, a fixed preprocessing pipeline outscored one selected by edge stability, including with added doublets or damaged cells. Among 28 methods run at default settings, mutual information outscored several tree-ensemble and regression methods. It also ran much faster than GENIE3 in separate timing measurements. Different methods typically shared few of their top-ranked edges. Adding a cis-regulatory motif prior increased agreement with CollecTRI for all three methods tested. For Pearson co-expression, the prior increased the AUPRC ratio in 117 of 119 datasets from distinct studies and improved mean early precision. Together, these findings support fixed preprocessing and simple expression-based methods as starting points and show why comparisons need to span multiple datasets.

## Introduction

Cells adjust gene expression in response to both internal and external signals. In both cases, much of this control is exerted by transcription factors (TFs), proteins that recognize specific DNA sequences and activate or repress the transcription of target genes. A gene regulatory network (GRN) represents these relationships as a graph in which nodes are genes, a subset of which encode TFs, and edges represent regulatory interactions.^1^ Therefore, reconstructing GRNs can help identify regulators and regulatory interactions that maintain cell identity and reveal how these relationships are disrupted in disease.

Before the widespread adoption of single-cell transcriptomics, GRNs were reconstructed by compiling experimentally validated interactions or by inferring statistical dependencies among genes across bulk transcriptomic samples. However, bulk profiles average expression across cells and can obscure regulatory differences between cell types or states within a sample. By measuring expression in individual cells, single-cell RNA sequencing (scRNA-seq) enables GRN inference within distinct cell populations. A wide range of computational methods are now available, including approaches adapted from bulk data analysis and methods developed specifically for single-cell data.^1, 2^

One way to infer a network from expression data is to score how closely pairs of genes vary together. Co-expression methods do this using correlation, robust correlation, or proportionality,^3, 4, 5^ and the same measures can be used to infer weighted interactions.^6^ Mutual information also provides a way to rank gene pairs, often with a correction for background or indirect effects.^7, 8, 9, 10^ Expression profiles can also be used to model each target gene as a function of its candidate regulators, while regression and tree-ensemble methods derive regulator importance from those fitted models,^11, 12, 13, 14^ and generative models learn the dependency structure directly.^15^ Co-expression modules also serve as the starting point for SCENIC, which retains targets supported by cis-regulatory motif enrichment.^16, 17^ CellOracle, on the other hand, draws on a different source of regulatory evidence, combining chromatin accessibility with gene expression to model the effects of perturbing transcription factors.^18^

However, all of these methods operate on data that have already been processed. Before inference, several decisions must be made, such as which barcodes correspond to cells, which cells pass quality control, whether to remove doublets, how to normalize the raw counts, which genes and regulators to keep, whether to correct for batch effects, and which cells to pool into one network. Best-practice guidelines recommend options for most of these steps, drawing on independent comparison studies,^19, 20^ and some steps have been examined directly. In a benchmark of eleven network inference methods on seven datasets, imputing with MAGIC did not improve accuracy and could lower it.^21^ For co-expression networks, a study of five normalization and imputation methods on bone marrow data reported that most introduced spurious gene-gene correlations through oversmoothing.^22^ Because gene and regulator filtering determines which regulator–target pairs can be scored, data preparation affects both the inferred networks and the set of interactions on which their accuracy can be evaluated.

Several benchmarks have compared inference methods. BEELINE evaluated algorithms on simulated data generated from synthetic networks and published Boolean models of biological processes, as well as on experimental scRNA-seq datasets, reporting moderate overall precision;^23^ CausalBench scored methods against large CRISPR perturbation experiments, indicating that methods using interventional data did not outperform methods using observational data alone.^24^ geneRNIB, a living benchmark, found that simple expression-based methods often outperformed more complex ones on perturbation-informed and predictive metrics, while prior-informed methods did better on a TF binding metric.^25^ These designs differ in how they prepare input, how they separate selection from evaluation and how they summarize accuracy (Table 1).

**Table 1.** Three design choices in three published benchmarks and in GRNBench, based on the published descriptions.

| **Design choice** | **BEELINE<sup>23</sup>** | **CausalBench<sup>24</sup>** | **geneRNIB<sup>25</sup>** | **GRNBench** |
|---|---|---|---|---|
| Input preparation | Experimental data: genes chosen by tests of variation along pseudotime; simulated data used as simulated | Strong perturbations kept; cells and genes filtered; counts normalized across batches | Datasets processed by their authors, then filtered further; most metrics on pseudobulk | Diagnosis, quality gates and a recorded pipeline chosen per dataset; fixed baseline by default without a reference |
| Reference and split | No train and test split described; self-loops ignored; only TF-outgoing edges on experimental data; six methods tuned against scoring references | 20 percent of the data held out, stratified by intervention target; biological references from interaction databases and ChIP-seq | No reference network; separate inference and evaluation data | Reference split within each regulator into a selection half and an evaluation half |
| What is summarized or tested | Simulated data: median over networks or models of per-network median AUPRC; experimental data: median early precision ratio | Predicted edges and sampled gene pairs, per cell line; five random seeds | Scores normalized within each dataset and metric, median as overall rank | The dataset; paired test with Holm over a declared family |

In addition, no ground truth is available for gene regulation in real data.^1^ Evaluation usually relies on curated collections of TFs and targets such as DoRothEA, which classifies interactions according to the evidence behind them,^26^ or CollecTRI, which compiles signed interactions from 12 resources.^27^ Because such references are incomplete, the resulting scores measure agreement with them rather than with the true network. Consequently, when two methods obtain different scores, it is often unclear whether the difference reflects the methods or the procedure surrounding them. Inferring a network from a new dataset therefore requires a procedure in which data preparation is explicit and repeatable, and in which methods, including new ones, are compared without choosing the preparation on the same interactions that are later used for scoring.

Here, we present GRNBench, an open-source framework that takes single-cell data from raw counts to network evaluation in a reproducible workflow (Fig. 1). GRNBench checks input quality, assembles a preprocessing pipeline from an evidence-graded knowledge base (Supplementary Fig. 1b) and records the rationale for each choice. It splits reference interactions within each regulator to hold out interactions from pipeline selection. Built-in and user-supplied methods receive the same preprocessed data, and paired comparisons use the dataset as the unit of analysis.

**Figure 1.**
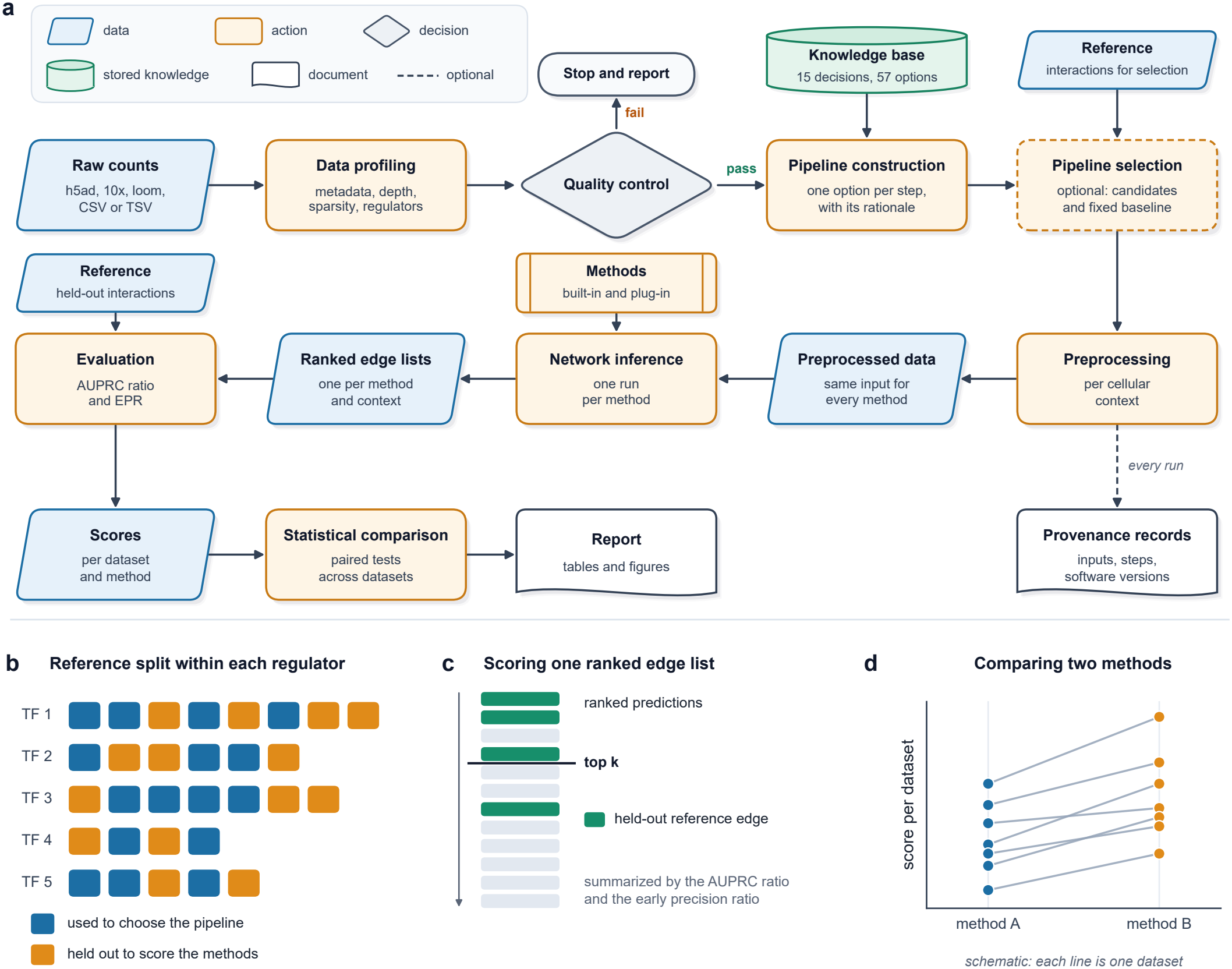
The GRNBench framework. **a)** Workflow from raw counts to the final report, available through the graphical interface and the Python API. Raw counts are profiled and checked by quality control. The knowledge base guides construction of the preprocessing pipeline. When a reference is available, candidate pipelines are compared on its selection half. All methods receive the same preprocessed data for each cellular context, are evaluated on the held-out half and are compared across datasets. Each run records its inputs, steps and software versions. Shapes distinguish data, actions, decisions, stored knowledge and documents. **b)** The reference is split within each regulator, so that the interactions used to choose the pipeline are never used to score the methods. **c)** Each ranked edge list is scored by the AUPRC ratio and the early precision ratio (EPR), where 1 is the conventional random baseline. **d)** Methods are compared across datasets with paired tests, each dataset counting as one observation. Panels b–d are schematic and show no data.

Across six preregistered experiments on 159 public datasets, we examined how scores vary across datasets and tested a fixed preprocessing pipeline against selection by edge stability. We then compared all 28 built-in inference methods (the random control excluded) and evaluated the effect of adding a motif prior to Pearson co-expression on a separate set of studies.

## Results

We report the results by question. Supplementary Table 1 gives the order in which the experiments were performed.

### Datasets and variation in accuracy

We selected 160 public human and mouse single-cell count matrices from *CZ CELLxGENE Discover*^28^ by script before running the inference methods, and 159 were scored (Fig. 2). Sets A and B contained 20 datasets each and were disjoint by dataset identifier. We used sets A and B to compare preprocessing strategies and motif priors and to benchmark the 28 inference methods (Fig. 3). Set C contained 120 datasets from 120 studies unused in the earlier GRNBench experiments and was used to test the motif prior for Pearson co-expression on those studies. The six experiments together covered 110 annotated tissues (Supplementary Table 1; Supplementary Note 4).

**Figure 2.**
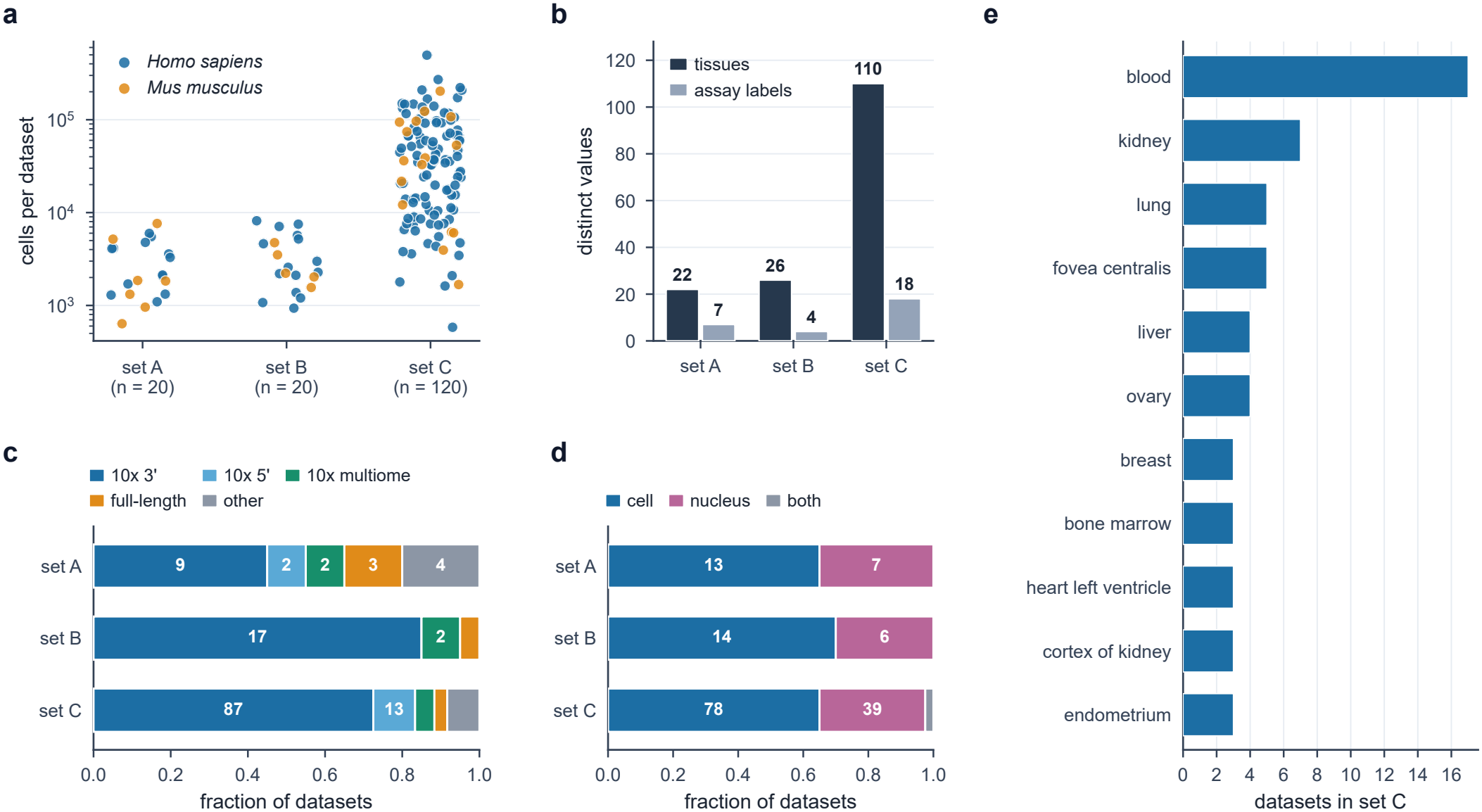
Public datasets used in this study. **a**, Cells per dataset (logarithmic scale) in sets A, B and C, by organism. **b**, Distinct tissues and assay labels per set. **c**, Assay families. **d**, Datasets measuring whole cells, nuclei or both. **e**, Tissues present in at least three datasets of set C; a dataset annotated with several tissues counts once for each.

**Figure 3.**
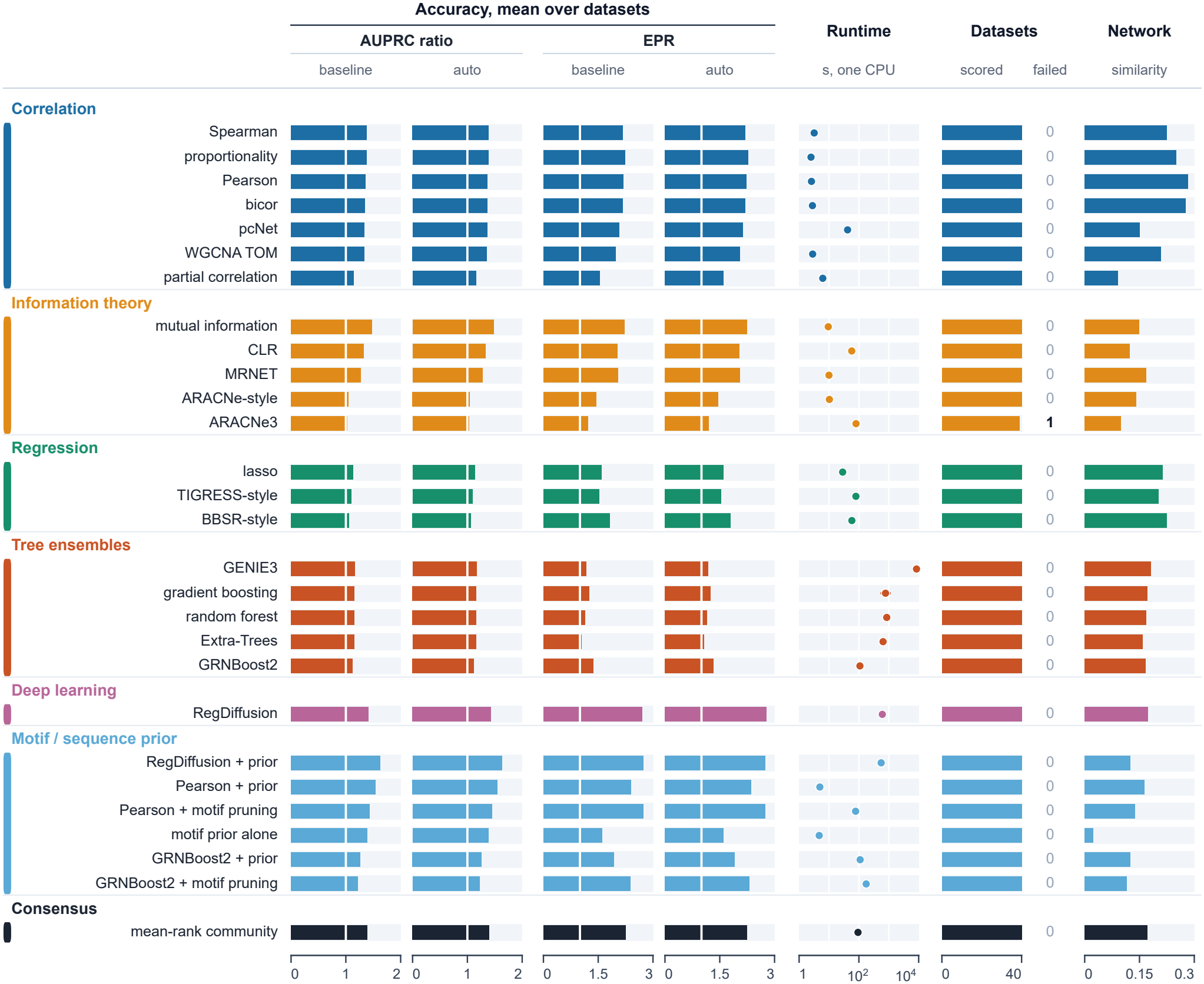
Overview of the 28 inference methods on sets **A and B**. Within each family, methods are ordered by mean AUPRC ratio with the fixed baseline. The panels show mean AUPRC ratio and EPR for both preprocessing arms, single-CPU runtimes on two separate sizing datasets, the number of datasets with a finite score, and mean Jaccard overlap between each method’s top 1,000 edges and those of the other methods on the baseline arm. White ticks mark the conventional random level. See Table 2 and Supplementary Table 4 for the pairwise tests.

Agreement with CollecTRI varied across datasets even with the same inference method. On sets A and B, the AUPRC ratio ranged from 1.01 to 1.85 for Pearson co-expression and from 1.02 to 1.22 for GRNBoost2 (Supplementary Fig. 2a). A ratio of 1 is the conventional random baseline.

**Table 2.** Accuracy on the CollecTRI evaluation half for 39 datasets, fixed baseline. The mean AUPRC ratios have descriptive, per-method 95% *t* intervals. Wins and losses reflect Holm-adjusted paired tests. Above control counts datasets with a higher score than the random control. No score counts failures among all 40 datasets.

| **Method** | **Label in Fig. 3** | **Group** | **Mean (95% interval)** | **Wins** | **Losses** | **Unresolved** | **Above control** | **No score** |
|---|---|---|---|---|---|---|---|---|
| regdiffusion_motif | RegDiffusion + prior | motif prior | 1.625 [1.557, 1.692] | 25 | 0 | 2 | 39 | 0 |
| pearson_motif | Pearson + prior | motif prior | 1.544 [1.472, 1.616] | 25 | 0 | 2 | 39 | 0 |
| mutual_info | mutual information | expression only | 1.478 [1.372, 1.584] | 15 | 0 | 12 | 38 | 0 |
| pearson_cistarget | Pearson + motif pruning | motif prior | 1.437 [1.365, 1.509] | 18 | 2 | 7 | 39 | 0 |
| regdiffusion | RegDiffusion | expression only | 1.417 [1.350, 1.484] | 15 | 2 | 10 | 39 | 0 |
| community | mean-rank community | expression only | 1.396 [1.335, 1.457] | 14 | 2 | 11 | 39 | 0 |
| motif_prior | motif prior alone | motif prior | 1.392 [1.346, 1.437] | 13 | 2 | 12 | 39 | 0 |
| spearman_signed | Spearman | expression only | 1.380 [1.298, 1.461] | 12 | 2 | 13 | 38 | 0 |
| propr_rho | proportionality | expression only | 1.379 [1.306, 1.453] | 14 | 3 | 10 | 39 | 0 |
| pearson_signed | Pearson | expression only | 1.357 [1.285, 1.428] | 12 | 3 | 12 | 39 | 0 |
| bicor | bicor | expression only | 1.352 [1.280, 1.423] | 12 | 4 | 11 | 39 | 0 |
| pcnet | pcNet | expression only | 1.341 [1.232, 1.450] | 5 | 2 | 20 | 34 | 0 |
| wgcna_tom | WGCNA TOM | expression only | 1.336 [1.239, 1.433] | 8 | 3 | 16 | 35 | 0 |
| clr | CLR | expression only | 1.328 [1.275, 1.381] | 12 | 4 | 11 | 39 | 0 |
| mrnet | MRNET | expression only | 1.276 [1.218, 1.334] | 11 | 7 | 9 | 37 | 0 |
| grnboost2_motif | GRNBoost2 + prior | motif prior | 1.258 [1.233, 1.282] | 12 | 7 | 8 | 39 | 0 |
| grnboost2_cistarget | GRNBoost2 + motif pruning | motif prior | 1.222 [1.199, 1.245] | 11 | 13 | 3 | 39 | 0 |
| genie3 | GENIE3 | expression only | 1.161 [1.134, 1.188] | 5 | 15 | 7 | 38 | 0 |
| gradient_boosting | gradient boosting | expression only | 1.159 [1.135, 1.183] | 5 | 15 | 7 | 39 | 0 |
| random_forest | random forest | expression only | 1.159 [1.132, 1.185] | 5 | 15 | 7 | 38 | 0 |
| extra_trees | Extra-Trees | expression only | 1.151 [1.123, 1.178] | 4 | 16 | 7 | 39 | 0 |
| ppcor | partial correlation | expression only | 1.146 [1.122, 1.170] | 4 | 16 | 7 | 38 | 0 |
| lasso | lasso | expression only | 1.137 [1.117, 1.157] | 4 | 16 | 7 | 39 | 0 |
| grnboost2 | GRNBoost2 | expression only | 1.121 [1.103, 1.138] | 4 | 20 | 3 | 39 | 0 |
| tigress | TIGRESS-style | expression only | 1.096 [1.082, 1.110] | 3 | 24 | 0 | 38 | 0 |
| bbsr | BBSR-style | expression only | 1.063 [1.049, 1.076] | 1 | 25 | 1 | 36 | 0 |
| aracne_dpi | ARACNe-style | expression only | 1.043 [1.030, 1.056] | 0 | 25 | 2 | 32 | 0 |
| aracne3 | ARACNe3 | expression only | 1.027 [1.019, 1.035] | 0 | 26 | 1 | 30 | 1 |

### Default preprocessing without a reference

Only five of the 57 options in the knowledge base drew on studies of GRN inference (Supplementary Fig. 1b). We therefore tested two practical ways to choose a pipeline without a reference. The stability-based rule favors pipelines that yield similar edges in two halves of the cells after penalizing associations with sequencing depth and batch. On set B, the fixed baseline scored higher on 13 of 20 datasets and improved the mean AUPRC ratio across Pearson, Spearman and CLR by +0.089 (95% interval +0.014 to +0.163, Holm-adjusted *P* = 0.0435). The advantage persisted after adding 20% doublets or damaging 15% of cells (Fig. 4a). Both pipelines had already been scored on the unmodified data. Supplementary Notes 1 and 6 detail the earlier run, study-level analysis and comparison with reference-based screening.

**Figure 4.**
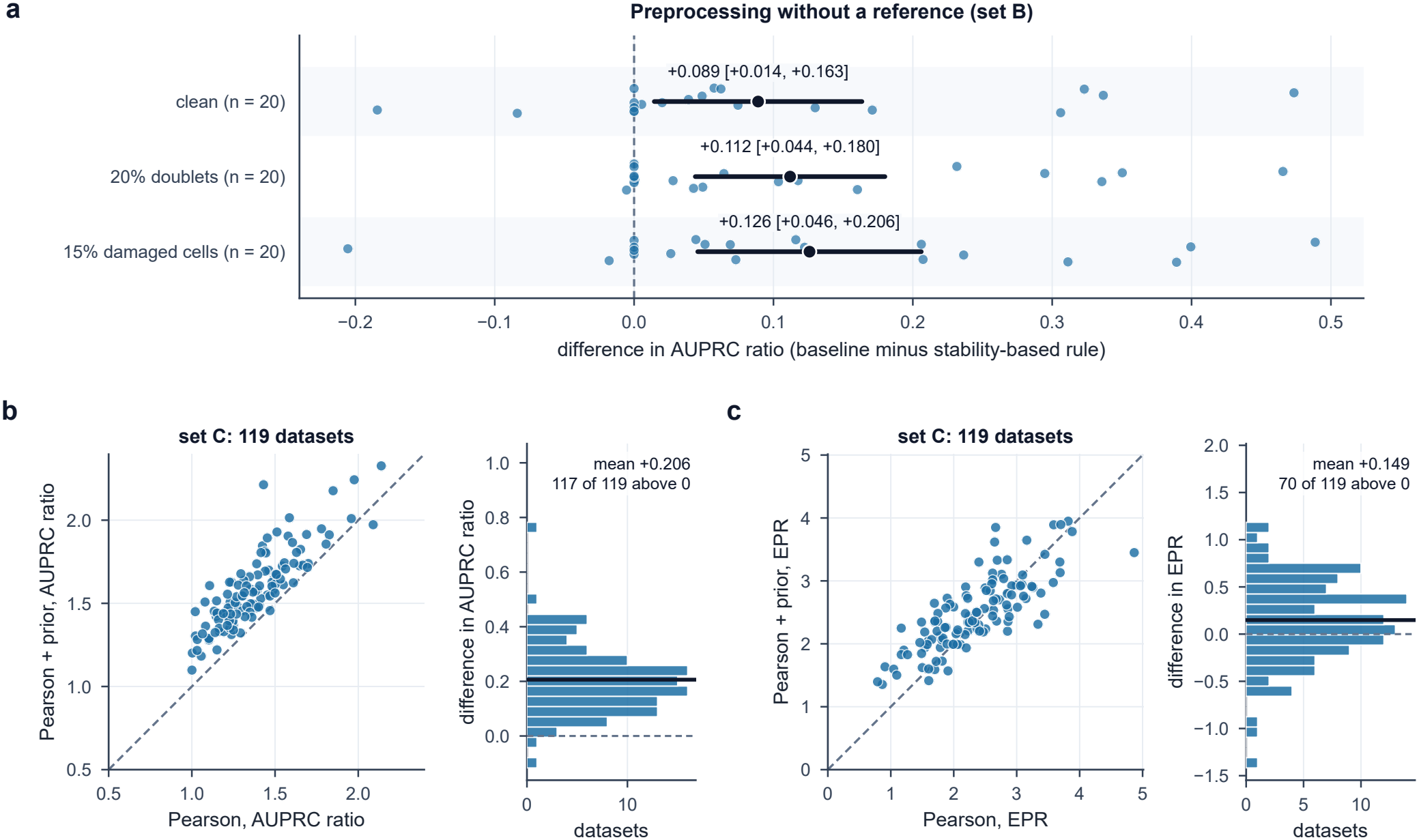
Preprocessing without a reference and the motif prior on independent datasets. **a**, Difference in AUPRC ratio between the fixed baseline and the stability-based rule on set B, using unmodified data, data with 20% added doublets, and data with 15% damaged cells. Points are datasets, and black markers show means and per-comparison 95% intervals. **b**,**c**, AUPRC ratio (**b**) and EPR (**c**) for Pearson co-expression with and without the motif prior on set C, with distributions of paired differences.

### Comparison of 28 inference methods

Mutual information and Pearson co-expression outscored GENIE3 on the CollecTRI evaluation half with fixed preprocessing (Fig. 3 and Table 2). ARACNe3 returned no edges on one dataset, leaving 39 of 40 for all 378 pairs. Holm-adjusted directional tests identified a winner in 269 comparisons. The other 109 remained unresolved (Supplementary Table 4).

The cisTarget motif prior increased the mean AUPRC ratio by +0.187 for Pearson, +0.137 for GRNBoost2 and +0.207 for RegDiffusion. The primary tests supported all three gains. Six methods used motif data, so comparisons with expression-only methods also reflect differences in inputs. Supplementary Note 6 covers earlier tests and compares the preprocessing arms.

In separate single-CPU runs on two sizing datasets, geometric mean runtimes were 9.4 s for mutual information and 8,469 s for GENIE3, summing both arms for each dataset. Across the 378 method pairs, the median dataset-averaged Jaccard index for the top 1,000 edges was 0.1431 with the fixed baseline (Supplementary Tables 6 and 7a).

### The motif prior on 119 independent datasets

On set C, adding the cisTarget motif prior to Pearson co-expression raised the mean early precision ratio (EPR) from 2.341 to 2.490 across the 119 scored datasets (preregistered primary endpoint; mean paired difference +0.149, 95% interval +0.067 to +0.230, Holm-adjusted *P* = 0.000424). The AUPRC ratio increased in 117 of 119 datasets and EPR in 70 of 119 (Fig. 4b,c; descriptive counts). The confidence interval for the primary EPR gain included values below +0.10, the smallest effect of interest used in planning. In the secondary analyses, EPR with the baseline pipeline rose by +0.199 (+0.131 to +0.267), and the AUPRC ratio by +0.206 (+0.183 to +0.229; *P* = 1.6 *×* 10^−35^) with the screened pipeline and +0.202 (+0.181 to +0.223) with the baseline. One of the 120 datasets could not be scored after a software fault (Supplementary Note 1).

The gains measure agreement with CollecTRI across pooled interactions. Differences in regulator weights and cisTarget coverage could contribute to this gain. The within-regulator test registered for set C is still pending (Methods, Experiments and settings).

Independent reruns on separate accounts reproduced the primary results of all six experiments (Methods and Supplementary Table 3).

## Discussion

GRNBench lets readers trace a benchmark score from raw counts to held-out evaluation. Methods share the same preprocessed expression data, and a split within each regulator reserves reference interactions for scoring after pipeline selection. The knowledge base records the rationale for each preprocessing decision and shows where direct evidence from GRN inference would help inform that choice.

When no reference is available, a fixed pipeline and a fast expression-based method give analysts a starting point. On sets A and B, mutual information outscored GENIE3, which took about 900 times as long in separate timing runs. Performance across datasets can guide method choice. The low overlap among top-ranked edges means that this choice can also change which interactions are nominated for follow-up. A motif prior can help prioritize candidates, and early precision shows whether the gain in reference agreement reaches the top of the list. For follow-up on a particular regulator, what matters is whether the prior improves the ranking of its targets.

The held-out scores measure agreement with CollecTRI, whose curation biases are shared by both halves of the reference. Because the reference is incomplete, some genuine interactions may count as negatives, and the evaluation focuses on well-annotated regulators. The all-method comparison reused two small sets that included datasets from the same studies. The measured differences apply to the GRNBench implementations and defaults tested, including eleven reimplementations checked on simulated networks.

Running all 28 methods on previously unused studies would show which comparisons hold up across a broader set of datasets. The registered analysis on set C asks whether the motif prior improves target ranking within each regulator relative to a gene-level propensity shared across regulators. A perturbation-derived reference would help determine whether the conclusions about method choice carry over when the evidence comes from changes in expression after a regulator is perturbed.

## Methods

### Input and ingest

Ingest reads h5ad, 10x Genomics, loom and CSV/TSV files. Only raw counts are accepted: negative values, matrices in which more than 0.01% of values are not integers, and non-finite values are refused, the first two with advice on where raw counts are usually kept. In an h5ad file, a validated `counts` layer, or `.raw` when the main matrix is not counts, replaces the main matrix, and the substitution is recorded. Integer input that still looks processed is warned about, not refused, because the thresholds of that check are provisional. A table with ambiguous orientation is refused until the user specifies its orientation, and an unreadable file is refused with its name and probable cause.

### Context, profile and quality gates

A dataset context is read from gene identifiers, cell and gene metadata and any accompanying notes, and each inferred fact is stored with its source. The profile records depth, sparsity, mitochondrial fraction, the likely protocol, batches, cell types and their confounding with batches, and the detected regulators. Quality gates are computed on the unfiltered matrix and return pass, warn or fail with the measured values. A failed gate stops cleaning unless it is explicitly overridden, which is recorded. In the planner, per-cell bounds default to median-absolute-deviation bounds, computed within each batch when batches differ in depth. The default mitochondrial gate warns above 10% and fails above 25%; for liver, heart, kidney, muscle and brown adipose tissue the planner relaxes the limits to 35 and 60%, values chosen by the authors and motivated by evidence that this fraction differs by tissue and species.^29, 30^

### Knowledge base, selector and screening

The knowledge base spans 15 decisions across 12 stages of preprocessing (Supplementary Fig. 1b). Each option records its implementation status, evidence level, usage notes and available references. The evidence categories distinguish GRN inference studies, co-expression studies, studies of general single-cell tasks, guidelines or expert consensus, and GRNBench heuristics. GRNBench runs 39 of the options; 12 require external tools (two of them, imputation and model-denoised expression, are refused by design), 5 are planned and 1 is judged not applicable.

A rule-based selector builds the cleaning pipeline from the knowledge base by applying rules to the dataset profile; every rule that fires records its change of score and its reason on the option concerned. The selector scores every option against the profile, picks the highest-scoring option that it can run, names the top-scoring option when it is one that it cannot run and flags close calls as uncertain. The user can switch a decision to any other option that runs and can change the filtering thresholds; the cellular context follows the stated network goal, and feature selection always keeps the detected regulators.

Optionally, candidate pipelines (the recommendation, its alternatives and a fixed baseline) are executed and five quantities are measured: retention; depth leakage, the median absolute Spearman correlation between each of the 300 most variable genes and library size after processing; batch leakage, the silhouette of batch labels in principal-component space; edge stability, the Jaccard overlap of the top 500 edges inferred on two disjoint, equal-sized halves of up to 150 cells each; and, with a reference, the AUPRC ratio of a fast proxy on the selection half (Pearson co-expression by default; the mean over Pearson, Spearman and CLR co-expression in the experiments reported here). Without a reference the fixed baseline is ranked first. The baseline pipeline requires at least 200 detected genes per cell and at most 20% mitochondrial counts when mitochondrial genes are present, keeps genes detected in at least 0.1% of cells and in no fewer than 3, removes no doublets, pools all cells, scales each cell to 10,000 counts followed by log1p, applies no batch correction and keeps the regulators plus 1,000 variable genes.

### Inference methods

GRNBench integrates 29 built-in methods (Supplementary Fig. 1a). The default set of 17 covers correlation, mutual information,^7^ CLR,^8^ ARACNe3,^31, 32^ partial correlation, lasso, random forest, GENIE3,^11^ GRNBoost2,^12^ RegDiffusion,^15^ a sequence-only cisTarget motif control^33, 34^ and combinations of expression methods with that prior (rank products, and pruning variants that follow the motif step of SCENIC^16, 17^). Eleven further methods are reimplementations from their publications (biweight midcorrelation,^3^ WGCNA topological overlap,^6^ proportionality,^4^ ARACNe-style pruning,^9^ MRNET,^10^ TIGRESS,^13^ BBSR,^14, 35^ pcNet,^36^ two tree ensembles and a mean-rank community^37^); the only result reported here that uses them is the comparison of all built-in methods (see Results). A seeded random ranking serves as a negative control. A method that cannot run is listed with its reason rather than silently skipped. Users add their own method as a Python function or class, a package entry point or a wrapped command or container, and it receives the same cleaned data and evaluation as the built-in methods.

Pearson and Spearman correlation score each regulator-target pair by the correlation across cells, ranked by its absolute value with the sign kept. Mutual information is the plug-in estimate on equal-frequency bins,^7^ and CLR standardizes it against the background of each gene.^8^ Partial correlation uses a Ledoit-Wolf shrunk precision matrix. Lasso fits an L1-penalized regression of each target on the regulators, and random forest uses per-target feature importance. GENIE3^11^ and GRNBoost2^12^ run through arboreto. ARACNe3 runs the released program, which has no stand-alone paper (it is described within Griffin et al.;^31^ see also ARACNe-AP^32^), built at commit `3d8791a23e3bd8fd0d74f3b8d48f912e81d00f14` of its repository and licensed for non-commercial academic and educational research; RegDiffusion runs the published diffusion model.^15^ The motif prior gives each pair the best rank of the target gene over the regulator’s motifs in the cisTarget ranking databases;^38^ our combinations with the prior rank pairs by the geometric mean of the method’s rank and the motif rank (rank product^39^), and the pruning variants place motif-supported edges first, following the pruning step of pySCENIC.^17^ The random baseline assigns seeded uniform weights.

The extra methods are reimplementations and differ from their originals. Biweight midcorrelation falls back to Pearson for genes with a median absolute deviation of zero.^3^ WGCNA topological overlap chooses the soft-thresholding power from the scale-free fit and refuses more than 6,000 genes.^6^ Proportionality is computed on log-normalized expression.^4^ The ARACNe-style method uses a G-test threshold and applies the data-processing inequality over TF triangles.^9^ MRNET keeps the direction from regulator to target.^10^ TIGRESS-style stability selection uses 50 resamples by default.^13^ BBSR-style regression preselects regulators with CLR and selects subsets by BIC.^14, 35^ pcNet regresses each gene on principal components of the others and refuses more than 4,000 genes by default.^36^ Extra-Trees and gradient boosting use scikit-learn. The community method averages the ranks of Spearman, CLR, partial correlation, lasso, MRNET and biweight midcorrelation.^37^ Extra methods were checked on simulated networks and unit properties only.

### Reference networks and the two halves

The reference is CollecTRI.^27^ For human, decoupler 2.2.0 downloads `CollecTRI_regulons.csv` from Zenodo record 8192729. For mouse, decoupler translates the network through the HGNC HCOP orthology table,^40^ downloaded at run time from https://storage.googleapis.com/public-download-files/hcop/ (files dated 2026-09-25). All six experiments used the same two CollecTRI files, identified by SHA-256 in the code archive. The set C experiment also reused the first experiment’s cisTarget v10 files and verified all eight reference and motif inputs at launch. The archived hashes identify the exact inputs even if the HCOP table changes under the same package version.

Per dataset, the reference keeps pairs whose regulator and target are both genes of the dataset, then the 150 regulators with the most such targets. Each regulator’s pairs are dealt, in seeded random order (seed 0), alternately to a selection half, seen only by pipeline screening, and an evaluation half, used for every reported score.

The regulator subset uses the whole reference but is identical for every model and arm and ignores expression and model output, so it cannot by itself favor one member of a pair. It does restrict every estimate to well-annotated regulators, and may amplify regulator-level effects if well-annotated regulators carry more motifs. We did not measure this. The motif prior is not built from CollecTRI, as the no-circularity item of the reporting checklist requires; CollecTRI’s twelve sources are curated databases, text mining and DoRothEA’s top confidence level; the last can include interactions that were partly supported by motif scans, and we did not measure how many edges depend on it.^26, 27^

### Metrics

Per context and arm, the candidate universe U holds every pair of a scored regulator and another gene, both present in the context. Positives are pairs of U in the evaluation half; the rest count as negatives, though they are unlabeled, not known non-edges. Unpredicted candidates share one bottom score and stay in every denominator.

Average precision is tie-aware: precision *P*_*b*_ and recall *R*_*b*_ are read only at boundaries *b* between distinct scores, with AP = ∑_*b*_(*R*_*b*_ − *R*_*b*−1_)*P*_*b*_. With prevalence *π* = positives*/*|*U*|, the **AUPRC ratio** is AP*/π*, where *π* is a conventional random baseline, not the exact expected AP. **EPR** (early precision ratio) is precision at k, k the number of positives, divided by *π*; a cut inside a tied block takes the expected precision under random order. A dataset’s value is the mean over contexts with a finite value, so a model failing in some contexts keeps a value, unlike exclusion rule (c); this did not happen in the motif experiments on sets A and B.

In the motif experiments on sets A and B both members of a pair share an arm, hence a universe. In the baseline experiment each pipeline is scored on its own universe; gene-set-changing candidates were kept out of the reference-based arm for this reason, but the reference-free rule may pick one.

### Statistics

The unit is the dataset. For a declared pair (A, B), a metric and an arm, `compare_units` takes the differences *d* over the *n* datasets scored for both and computes two one-sided paired Student *t* tests with *n* − 1 degrees of freedom. The test statistics for *A > B* and *B > A* are 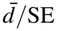 and 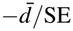, respectively, where 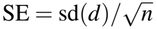. Both directions of every declared pair enter one Holm family^41^ per metric and arm (per condition in the baseline experiment): 4 hypotheses for each experiment on set A, 10 for the set B experiment, 4 for the baseline experiment, and 2 for each of the four families of the set C experiment, EPR and AUPRC ratio each in the auto and the baseline arm, since its one declared pair has two directions; the primary H1 is the EPR, auto family; the family of that experiment’s registered within-regulator test also has 2. A direction is supported if its adjusted p is below 0.05; otherwise the pair is unresolved, which is not equivalence.

For each pair in the preprocessing and motif experiments we report the 95% interval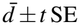, where *t* is the 1 − *α/*2 Student quantile with *n*− 1 degrees of freedom and *α* = 0.05. The interval is for one pair; the decision follows the Holm-adjusted *P* value.

The test assumes independent datasets and roughly normal differences, and is conditional on the one reference (and motif database) shared by all datasets. Every result is labeled confirmatory or exploratory; exploratory results back no headline claim.

### Datasets

The dataset lists were fixed before inference using *CZ CELLxGENE Discover*.^28^ The sampling rules, assay composition and study exclusions are documented in Supplementary Note 4. Dataset identifiers and SHA-256 hashes are in the code archive (Data availability).

The registered rules report as missing files that could not be fetched, failed their hash check or were refused at ingest where specified. Datasets with fewer than 50 reference edges among their genes were not scored. A model failure removed the dataset from that model’s comparisons only. A task unfinished after its original run and one identical resubmission was reported missing under the registered timeout or memory rule. No outliers were removed. Supplementary Note 1 lists the applied exclusions and deviations. Sets A and B were selected by dataset identifier, and some datasets shared source studies. Set C used one dataset per previously unused CELLxGENE collection (Supplementary Note 4).

### Experiments and settings

#### Datasets

Two experiments on set A, 20 CELLxGENE dataset ids (Methods, Datasets) that no earlier experiment had scored, tested the motif prior, first with Pearson co-expression and then with GRNBoost2 and RegDiffusion; the second is therefore not blind to the prior, which the first had already tested on those datasets. A third motif experiment, with all three models, used 20 other datasets (set B) whose ids no earlier experiment had used. The baseline experiment reused set B for another question, and its rule was developed on set A in an exploratory study. The fifth experiment used a third set, set C, of 120 datasets from 120 different CELLxGENE studies (human and mouse, mostly 10x 3’; one dataset per study), the confirmatory part of a pre-specified pool, which no earlier experiment had used and of which 119 were scored. For sets A and B, earlier datasets were excluded by id, not by source study; same-study datasets, a probable near-duplicate and each set’s earlier use are described in Methods, Datasets and Supplementary Table 1. The datasets of each set, with organisms, assays and distinct tissue labels, are listed in the code archive (Data availability). The sixth experiment, the comparison of all built-in methods, reused sets A and B (Methods, Protocol for the 28-method benchmark).

The first set A experiment ran Pearson, `motif_prior` and Pearson with the prior; the second ran RegDiffusion and GRNBoost2, each with and without the prior; the set B experiment ran all of these except `motif_prior` ; the set C experiment ran only Pearson and Pearson with the prior (`pearson_signed` and `pearson_motif`). Pearson scores a pair by the absolute correlation across cells. GRNBoost2^12^ runs through arboreto 0.1.6 with seed 42; RegDiffusion^15^ 0.2.3 on CPU torch 2.14.0, 1,000 steps, seed 0. `motif_prior` gives each pair the best rank of the gene over the regulator’s motifs in the species’ two cisTarget v10 ranking databases^38^ (https://resources.aertslab.org/cistarget/); motif-less regulators and genes outside the rankings get the worst rank. A model “with the prior” (`<model>_motif`) ranks its edges by the geometric mean of their own rank and their motif rank, the rank product^39^ applied to two rankings rather than to replicates.

Each dataset is scored under two pipeline arms. The **baseline** pipeline is fixed: fixed QC thresholds, no doublet removal, one pooled context, scaling of each cell to 10,000 counts followed by log1p, no batch correction, the regulators plus 1,000 variable genes. **Auto** is the engine’s choice among up to four candidates and the baseline, by mean selection-half AUPRC ratio of Pearson, Spearman and CLR. The four motif experiments use auto for the primary endpoint. Records fix at most 3,000 cells per context (subsample seed 0) and Scrublet seed 0.^42^

The baseline experiment compares pipelines by the mean evaluation-half AUPRC ratio of Pearson, Spearman and CLR: the baseline; the stability-based rule (edge stability across two halves of the cells minus depth and batch leakage); and the best selection-half candidate keeping the baseline’s gene set. Besides clean data, two degradations were pre-registered: 20% added doublets, and 15% of cells keeping 30% of their non-mitochondrial counts. Both rules skip candidates without an evaluation score, which can only favor the rule-chosen arm (the reference-free arm in H1, the reference-based arm in H2).

Each experiment record pins the code commit and the locked software environment (Supplementary Note 5).

In the second set A experiment, the datasets had already been used to evaluate the prior. The set C experiment addressed the EPR question raised by the first set A experiment. An exploratory decomposition of pooled AUPRC examined two mechanisms. The first is regulator-level reweighting, since each regulator takes its best rank over all its motifs. The second is database coverage. Genes absent from cisTarget tie at the worst rank, and genes retained without a symbol can never be reference positives. The registered within-regulator test compares the actual motif prior with a gene propensity shared across regulators. The decomposition and the pair-free degree baselines were exploratory and did not undergo independent reproduction.

### Protocol for the 28-method benchmark

The benchmark included 17 default methods and 11 reimplementations. We used the fixed baseline for the primary AUPRC-ratio endpoint because the automatic arm selects its pipeline with Pearson, Spearman and CLR co-expression as proxies, which could favor those methods. The three secondary endpoints, the EPR on the baseline arm and the AUPRC ratio and the EPR on the automatic arm, each form their own Holm family and never replace the primary one. A method with no finite score on more than 10% of the scored datasets would have been left out of a family, and every dataset on which a remaining method had no finite score was left out of that family (complete cases); this removed one dataset, `10x-3-v2__mus-musculus__spinal-cord__8ef59750`, because of `aracne3`, which kept no edges there. Every pair of methods is a declared comparison: for each pair, two one-sided paired *t* tests over datasets, with Holm adjustment over all 756 directed hypotheses of the 378 pairs of a family, at *α* = 0.05, run with `grnbench compare`. The pair intervals are Bonferroni-simultaneous over the pairs, so that an interval can contain zero for a pair that the Holm-adjusted test supports; the interval of one method in Table 2 is a two-sided 95% *t* interval over datasets for that method alone, and is descriptive. Seconds per method, the Jaccard index of the top 1,000 edges of every two methods and the scores next to the random negative control were declared as descriptive, outside every family and never tested. Three checks declared before any table was built from the rows (a failed method scored as random, one unit per organism and tissue, and a logarithmic scale) are exploratory and replace no registered decision.

Supplementary Note 6 documents prior exposure and the descriptive analyses of runtime and edge overlap.

### Pre-registration and reproduction

The pre-registration section of each experiment record (hypotheses, endpoints, datasets, exclusions, family, decision rule) is pushed before the run; later changes are recorded as dated deviations or dated notes, not as silent edits.

A result qualifies as reproduced when a second author reruns it from its registered record with hash-checked data on a separate account. An independent second author reran and signed the 28-method benchmark, which met the Level 2 criteria. Supplementary Note 1 records deviations and exclusions. Supplementary Note 2 and Supplementary Table 3 document the six reruns.

A rerun by a second person is judged at one of two levels. At Level 1 every numeric field of the rows agrees within a relative tolerance of 10^−9^ on a platform class registered in advance. At Level 2, on any platform, the rerun has the same task set and the same number of units for each declared comparison, the same direction and the same Holm decision for every declared comparison, and a mean paired difference between its per-dataset primary values and the committed ones that lies within a margin (the reproduction delta; 0.02 AUPRC-ratio units by default) by two one-sided *t* tests at *α* = 0.05.

### Software and interface

GRNBench 0.8.0 is a Python package (Python 3.11) with a command line and a local graphical interface built with Streamlit,^43^ which listens only on the user’s computer by default; the two share the code that cleans data, runs methods and scores them. The knowledge-base planner with its data-driven thresholds, the screening of candidate pipelines and the reference split are available in the interface and the Python API; the command line chains preprocessing, inference and evaluation without the diagnosis, selector or screening. The interface offers a quick run, seven step-by-step screens and two screens that explore the data and the inferred networks. Doublet scoring uses Scrublet.^42^ GRNBench refuses a reference with no edge among the candidate pairs. Each preprocessing run writes a manifest with the input checksum, quality gates, every step with its parameters and software versions, and a plan made by the selector is saved with the reason for each decision.

## Use of large language models

AI coding assistants were used to write part of the software, to run and check analyses and to gather sources, under the authors’ direction; the authors are responsible for all content.

## Data availability

All input data are public. In the Zenodo archive, `grnbench-0.8.0.zip` contains `experiments/datasets.tsv`, which lists input paths, source URLs or accessions, versions, dates and SHA-256 hashes. The confirmatory dataset IDs are in the same directory, in `EXP-20260925-LM-2.datasets.tsv`, `EXP-20261002-LM-1.datasets.tsv` and `EXP-20261022-GB-1.datasets.tsv`. Sources: CZ CELLxGENE Discover; CollecTRI from Zenodo record 8192729 through decoupler 2.2.0, translated to mouse through HGNC HCOP orthologs, and DoRothEA queried from OmniPath through decoupler 2.2.0, retrieved on 2026-09-25; cisTarget v10 motif rankings from resources.aertslab.org. The HCOP table and OmniPath can change under a fixed package version, so runs are tied to the hashes of the files they read. The manifest records the SHA-256 hashes of the reference snapshots. Later downloads may yield different hashes if the sources change. The corresponding author can provide the registered snapshots subject to the source licences. Licences: CELLxGENE and 10x datasets are CC BY 4.0 according to their sources (not checked dataset by dataset), CollecTRI and scPerturb (the Replogle perturbation data) CC BY 4.0, the BEELINE data CC BY-NC 4.0, HGNC CC0 and MGI CC BY 4.0; DoRothEA, queried through OmniPath, has no single license (the databases it draws on carry their own, and its R package is intended for academic use only); the ARACNe3 program is under a non-commercial license for academic and educational research by non-profit entities, which says nothing about its outputs; the cisTarget rankings and the paul15 loader state none as far as we found. The software deposit contains none of these database or data files.

The archive contains per-dataset rows, reports and diagnostic figures from the first five experiments in `benchmarks/results/<EXP-ID>/`. Run `python paper/make_figures.py` to regenerate their tables. Results of the 28-method benchmark are in `benchmarks/results/EXP-20261202-GB-1/` in the private project repository. Edges and processed data are stored outside Git and are not deposited. The commands in each record regenerate them from the public inputs, subject to the platform differences described in Supplementary Note 2.

## Code availability

GRNBench is released under the MIT license, copyright held by The grnbench authors. The code of version 0.8.0 is publicly available on Zenodo at DOI 10.5281/zenodo.24262690. Snapshots of the code that ran the five experiments are part of the same Zenodo record (Supplementary Note 5). The environment is pinned in `requirements/lock-py311.txt` for Python 3.11; RegDiffusion adds regdiffusion 0.2.3 and CPU torch 2.14.0, and reading `.loom` files needs the optional loompy package (extra `loom`; version 3.0.8 in the lock). The twelve extra methods (eleven from the literature and the `random_baseline` negative control) need nothing outside the lock.

## Author contributions

CRediT roles:

- G.B.: Conceptualization, Data curation, Formal analysis, Investigation, Methodology, Software, Validation (end-to-end test of the tool), Visualization (interface), Writing - original draft, and Writing - review & editing.
- L.D.S.: Conceptualization, Data curation, Formal analysis, Investigation, Methodology, Software, Validation, Visualization, and Writing - review & editing.
- L.M.: Data curation, Formal analysis, Investigation, Methodology, Project administration, Software, Validation, Visualization (figures), and Writing - review & editing.
- A.R.: Writing - review & editing.
- A.T.: Conceptualization, Formal analysis, Resources, Supervision, and Writing - review & editing.

## Supplementary information

### Supplementary Note 1: Deviations and applied exclusions

First set A experiment: a report crash on truncated dataset ids, fixed after the run (undated), report regenerated from unchanged rows; figures kept for 3 of 20 datasets (size rule).

Second set A experiment: the first job failed before scoring (disk full) and was resubmitted once (rule d); one dataset left the RegDiffusion pair (pre-registered rule c, an applied exclusion rather than a deviation); LaTeX regenerated, values identical.

Set B experiment: none.

Baseline experiment: no deviation from the pre-registration. Before anything was scored: two launch corrections, one bringing engine fixes absent from the development study, and one failed launch. The primary comparison was non-blind. Result files committed the day before the experiment was registered already held both arms on unmodified data for these 20 datasets, with the same 20 differences, and whether they were inspected is not recorded; that earlier run did not include the added-doublet and damaged-cell conditions.

Set C experiment: three deviations, none changing a number: the one resubmission of the same commit, after the first job reached its 24 h limit, ran with 4 parallel workers instead of 2 and a fresh temporary folder (operational); `10x-5-v1/homo-sapiens/bone-marrow` (965386e9) failed at its only attempt with a division by zero (a software fault, fixed after the run), which is not the timeout or memory failure that rule (e) names, so the decision to report it as missing under rule (e) is not a clean fit of the rule (analyzed n is 119 either way, since the row has no model score); and the registered report command refuses a run with a retryable row, so the report was made with its documented `--partial` option and is marked partial. Two further deviations concern the within-TF test only and were written before it had run: a Holm family of 2 for it as registered, in an analysis block added to the motif-sensitivity script, and its run commit (d409d92, not the commit that added the block). In the set C experiment, no dataset was excluded under rules (a) to (d).

Comparison of all built-in methods: four amendments dated 2 and 3 December 2026, the first three before any run and the fourth after the main job ended and before any table, comparison or figure was built from its rows; the dated notes of the run are in section 3 of its record. One dataset was left out of every family under the complete-case rule (`aracne3` kept no edges there).

The record declared neither a reproduction delta nor a platform class (Methods, Protocol for the 28-method benchmark).

The lettering of exclusion rules differs between records. In the second set A experiment, (a) is the fetch or hash rule, (b) the minimum of 50 reference edges, (c) the model-failure rule and (d) the resubmission rule. Set C inserts a rule for files refused at ingest as (b), shifting its minimum-edge, model-failure and resubmission rules to (c), (d) and (e), respectively.

### Supplementary Note 2: Reruns

Reruns were judged by the rules given in Methods, Pre-registration and reproduction, and their outcomes are summarized in Supplementary Table 3.

Both declared primaries of the second set A experiment and all three of the set B experiment matched at a relative tolerance of 1e-9; for the set B experiment, 1 of 1,860 compared row fields differs, the warning count of one dataset, not a score. An earlier rerun of the first set A experiment on Linux missed its exact tolerance; a later rerun met the equivalence rule. An earlier rerun of the baseline experiment matched both primary results exactly but failed the row check fixed before it ran, its rows differing only in timing fields, and remains classed as different; a new rerun of the same code, registered under the equivalence rule, kept the same 60 tasks and the same n, direction and Holm decision on the 6 declared comparisons, and both primaries met the equivalence margin of 0.02 AUPRC-ratio units. The rerun of the set C experiment used the commit of the original run and the 120 registered tasks, run in three shards of 40 (a storage-only deviation) with one allowed identical retry of the third, scored the same 119 and left the same dataset unscored, and kept the same n, direction and Holm decision in all 4 declared comparisons; for the per-dataset primary EPR lift, rerun minus committed has mean +0.000000 (n = 119), and, since every per-dataset difference is exactly 0, the equivalence test at the margin of 0.02 EPR registered before the rerun gives a degenerate p = 0, so the equivalence rule is met; all 238 primary metric inputs also agree at a relative tolerance of 1e-6, a diagnostic that does not decide the verdict. The set C experiment has n = 119: one of the 120 datasets (`10x-5-v1/homo-sapiens/bone-marrow`, 965386e9) failed with a division by zero (a software fault, fixed after the run) in the original run and in both attempts of the rerun, and is reported missing under rule (e), and the original report is marked partial (Supplementary Note 1). The rerun shows computational equivalence only.

The earlier rerun of the first set A experiment, on a Linux cluster against the original Windows computer, required the per-dataset primary values to match within a relative tolerance of 1e-9. All 40 values differed, by a relative 2.22e-07 to 2.81e-02. Near-tie planner choices changed in 3 datasets. The rerun estimate was +0.183 (+0.138 to +0.229; n = 20; p_Holm = 1.39e-07), against the registered +0.182 (+0.138 to +0.227). Its direction and verdict did not change. It remains classed as different under the exact rule fixed before it ran. A new rerun then tested the equivalence rule: the same 20 tasks and eight declared comparisons kept their directions and Holm decisions, and the mean paired difference, +0.00084, met the registered equivalence margin 0.02 (TOST p = 2.08e-18).

The second author of the 28-method rerun checked the tasks, the input hashes, job outputs and reported results on a separate cluster account and signed the record. Normalizing line endings in the two CollecTRI files restored their registered SHA-256 hashes. All 40 tasks finished, and all four endpoint families kept 39 datasets, 28 methods and 378 pairs. The non-timing row fields agreed at zero tolerance, the four long tables and their listing files were byte-identical, and all 1,512 pair identities, winners and Holm decisions matched. Recomputed pair differences differed by at most 1.89 *×* 10^−15^. All 39 paired per-dataset primary differences were exactly zero, meeting Level 2 numerical equivalence for any positive margin. The record specified neither a reproduction delta nor a platform class. The team’s 0.02 AUPRC-ratio margin had been fixed before the experiment, on 16 October 2026, and was applied to this rerun after the outcome was known. Level 1 requires a platform class registered in advance.

### Supplementary Note 3: Release testing

During qualification of the 0.8.0 release, the full test suite passed on Linux (3,677 tests passed, 20 skipped) and Windows (3,687 passed, 10 skipped) on the release candidate and on macOS (3,677 passed, 20 skipped) on the release tree, and the installed package ran the documented quick start.

One evaluator outside the author group installed the 0.8.0 wheel on Windows and completed, without help, all eight tasks of the command-line test protocol, which cover installation, the command-line workflow on demonstration data and the launch of the interface (mean clarity score 4.625 of 5). The protocol checked only that the interface starts (its task 2 runs `grnbench ui`); the evaluator’s later use of the interface was exploratory, unrecorded and supports no claim. Every step was tested in the interface and on the command line, wherever each offers it.

### Supplementary Note 4: Dataset selection

The data of the six confirmatory experiments are public single-cell RNA-seq count matrices from *CZ CELLxGENE Discover*.^28^ Sets A and B, 20 datasets each and disjoint by dataset id, were chosen by a script (`fetch_cellxgene.py`) that took up to 20 human and mouse datasets of at most 60 MB from the day’s public listing, skipping targeted panels and every dataset id used before. Set A was drawn with 31 ids excluded, set B with 51 excluded, set A’s among them. The rule was committed before any model saw the set; selections and SHA-256 hashes are in the code archive. Set A holds 13 Homo sapiens and 7 Mus musculus datasets, 7 assays and 22 annotated tissues; set B holds 15 and 5, 4 assays and 26 tissues. The pre-registration of set A states 16 human and 4 mouse datasets and 8 protocols; an erratum corrects this to the counts of the committed list. A third set, set C, holds 120 datasets: the confirmatory part of a pre-specified pool of datasets, none of them used by any earlier experiment, scored with `pearson_signed` and `pearson_motif` only. Set C excludes by study, not only by dataset id: from one saved copy of the CELLxGENE curation, a script scanned all experiment records and results on the main branch and on the 52 remote branches and excluded the 71 datasets used before, in 43 studies, together with every other dataset of those studies; the fetch script kept human and mouse datasets of at most 2 GB and 500 to 500,000 cells, skipped targeted and ATAC assays and took one dataset per study, the smallest file of each; the pool is the first 200 of a round-robin over assay and organism, from 202 eligible studies, and a split script (seed 42) assigned 120 of them to the confirmatory part by the SHA-256 of seed and dataset id, before any score. The pool was redrawn before any dataset was scored, after six datasets of the first draw proved to have been scored by an earlier experiment. Set C holds 104 Homo sapiens and 16 Mus musculus datasets (87 10x 3’, 13 10x 5’, 6 10x multiome, 4 full-length and 10 of other assay families) and 42 datasets with nuclei (39 single-nucleus, 3 mixed cell and nucleus), 65.5 GB in all; 119 of the 120 were scored (Supplementary Note 1). The CELLxGENE datasets are CC BY 4.0 according to their source, which was not checked dataset by dataset; the data files are downloaded by the reader and are not part of the software deposit.

An audit found three same-study pairs in set A and one dataset that likely duplicates a dataset used in exploratory work on the motif hypothesis. Set B has four same-study pairs across its 20 datasets and appears to share source studies with set A, including the Alzheimer’s disease entorhinal-cortex study and the ageing mouse atlas. The three motif experiments on sets A and B have no recorded study-level analysis.

### Supplementary Note 5: Code versions

Each experiment record pins the code commit (first set A experiment `67ca880`, second `84f28e1`, set B `fcc9d55`, baseline `a1532ba`, set C `7e4bcb6`, comparison of all built-in methods `1791192`) and the locked software environment (`requirements/lock-py311.txt`).

The software counts in the description of the tool and in the abstract were checked against the tagged release (commit `7530b8c`). The record of each confirmatory experiment names the commit it ran. The commits pinned for the experiments on sets A and B are not part of the release history, because changes are squash-merged. The set C record pins `7e4bcb6`, which is not part of it either and predates the software-fault fix. The same Zenodo record holds the code of these five run commits and of the commit of the two reruns of the first set A experiment (`1d07221`), each as a separate single-commit export without repository history, labeled a historical execution snapshot: internal files are left out and host names are replaced, and the record’s `README-archive.md` lists each commit with its experiment, its checksum and the export checks it does not pass. The run commit of the comparison of all built-in methods, `1791192`, was the head of a development branch at launch; it is not part of the release history and not part of that Zenodo record. The two exploratory studies behind statements on the baseline and set C experiments, the development of the baseline rule and a decomposition of the Pearson lift, have no snapshot of their run commits; their records and result files are in the release archive.

### Supplementary Note 6: Additional benchmark analyses

#### Preprocessing

On set B, the fixed baseline outscored the stability-based rule after adding doublets (+0.112, 95% interval +0.044 to +0.180, *P* = 0.00544) and after damaging cells (+0.126, +0.046 to +0.206, *P* = 0.00778). On unmodified data, aggregating the primary paired difference by study gave +0.106 across 16 collections (Holm-adjusted *P* = 0.0508). The dataset-level signed-rank sensitivity test gave a raw one-sided *P* = 0.00994. The strategies may keep different genes, so their scores can cover different candidate pairs. Screening against a reference among candidates that kept the baseline’s gene set was unresolved on unmodified data (+0.023, −0.008 to +0.053, *P* = 0.201) and with damaged cells (+0.018, −0.010 to +0.046, *P* = 0.292), and improved the score with added doublets (+0.024, +0.008 to +0.039, *P* = 0.00613). Without a reference, GRNBench tries the fixed baseline first and uses the stability-based rule if the baseline is refused or fails.

#### Motif prior on sets A and B

On the reference-screened arm, adding the prior by rank product increased the AUPRC ratio in all six registered comparisons across the two sets (Supplementary Fig. 2b and Supplementary Table 2). The secondary EPR comparison supported a gain for GRNBoost2 on both sets. The EPR comparisons for Pearson and RegDiffusion remained unresolved (Supplementary Fig. 2c). One set A dataset was excluded from the RegDiffusion comparison after a model failure. The fixed baseline gave the same decisions. The pipelines coincided on 12 of 20 datasets in the first set A experiment and 13 of 20 in set B. The remaining declared comparisons, including Pearson with the prior versus the prior alone, are in Supplementary Table 2.

#### Automatic and fixed preprocessing in the 28-method benchmark

The secondary families supported 271 pairs for the AUPRC ratio on the automatic arm, 251 for EPR on the fixed baseline and 245 for EPR on the automatic arm (Supplementary Table 5). For every method, the two arms’ means differed by less than 5% of the fixed-baseline mean for both metrics. The largest relative difference in the AUPRC ratio was 0.015 for pcNet. Of the 269 supported primary comparisons, 32 involved two previously scored methods, 130 involved one and 107 involved neither. Ten methods had a score on at least some of these datasets, including GRNBoost2 with motif pruning on two. The counts concern prior scoring of individual methods. Exploratory sensitivity checks are in Supplementary Table 8.

#### Runtime and edge overlap

Timing used one CPU per method on two datasets outside sets A and B, on a separate computer. Proportionality took 2.498 s (Supplementary Table 6). With the fixed baseline, dataset-averaged Jaccard overlap across the top 1,000 edges ranged from 0.002759 for GENIE3 and the motif prior alone to 0.9287 for bicor and Pearson. Supplementary Tables 7b and 7c list the most and least similar pairs. Ties at the cutoff were broken by saved edge order, and shorter lists contributed all their edges. Supplementary Table 7a gives the counts of tied, short and missing lists. Runtime and overlap were descriptive and fell outside the independent rerun’s scope.

#### Terminology in registered reports

Some records on sets A and B describe the tests as *two-sided per direction*. The code tests each direction with a one-sided paired *t* test and enters both into the Holm family. For the preprocessing and motif reports, the interval code is labeled simultaneous but receives one pair at a time, so each printed interval covers a single pair. The 28-method comparisons pass all pairs together and report Bonferroni-simultaneous pair intervals. In both cases the decisions use Holm-adjusted *P* values.

**Supplementary Table 1.**
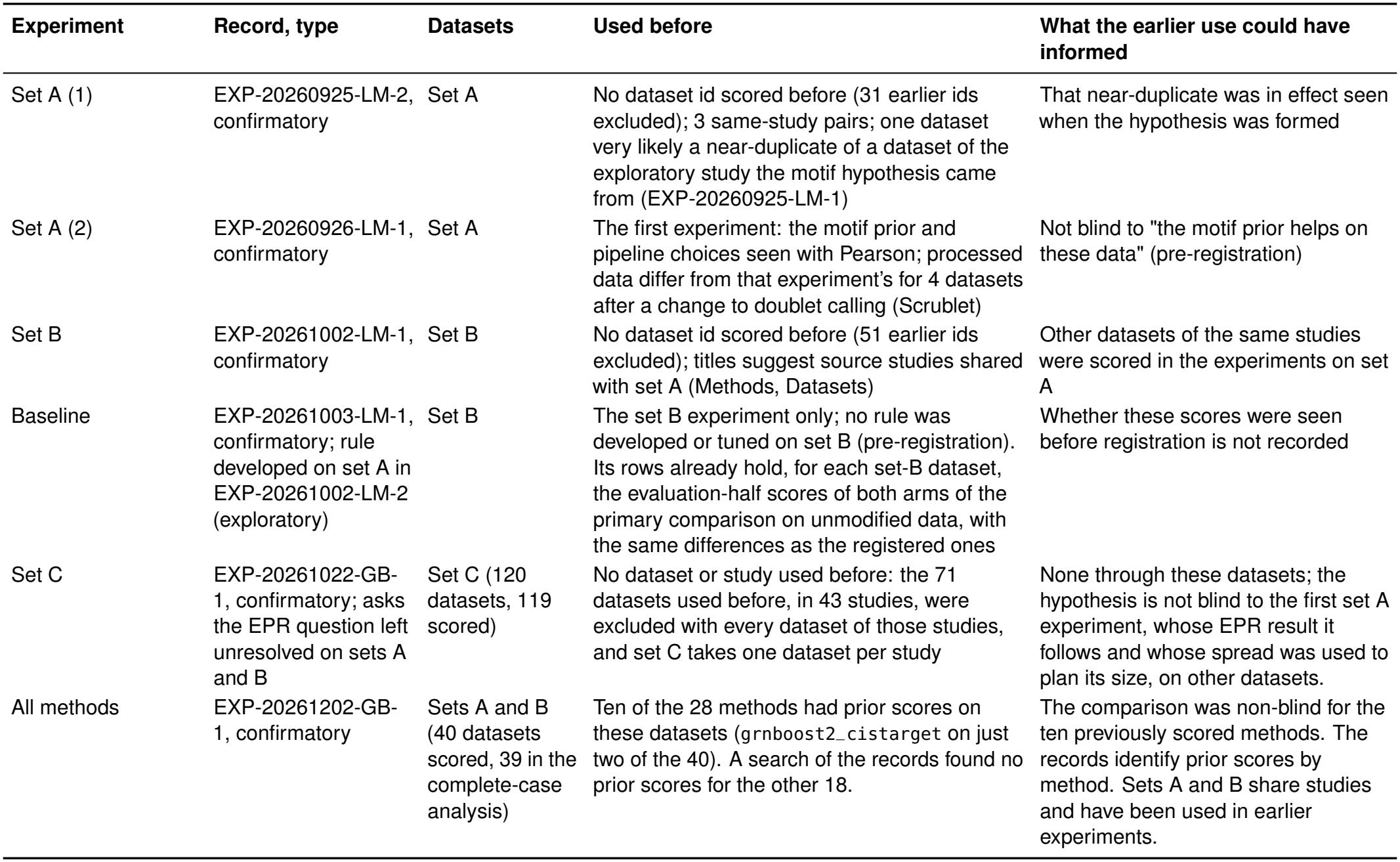
Dataset lineage.

| **Experiment** | **Record, type** | **Datasets** | **Used before** | **What the earlier use could have informed** |
|---|---|---|---|---|
| Set A (1) | EXP-20260925-LM-2, confirmatory | Set A | No dataset id scored before (31 earlier ids excluded); 3 same-study pairs; one dataset very likely a near-duplicate of a dataset of the exploratory study the motif hypothesis came from (EXP-20260925-LM-1) | That near-duplicate was in effect seen when the hypothesis was formed |
| Set A (2) | EXP-20260926-LM-1, confirmatory | Set A | The first experiment: the motif prior and pipeline choices seen with Pearson; processed data differ from that experiment's for 4 datasets after a change to doublet calling (Scrublet) | Not blind to "the motif prior helps on these data" (pre-registration) |
| Set B | EXP-20261002-LM-1, confirmatory | Set B | No dataset id scored before (51 earlier ids excluded); titles suggest source studies shared with set A (Methods, Datasets) | Other datasets of the same studies were scored in the experiments on set A |
| Baseline | EXP-20261003-LM-1, confirmatory; rule developed on set A in EXP-20261002-LM-2 (exploratory) | Set B | The set B experiment only; no rule was developed or tuned on set B (pre-registration). Its rows already hold, for each set-B dataset, the evaluation-half scores of both arms of the primary comparison on unmodified data, with the same differences as the registered ones | Whether these scores were seen before registration is not recorded |
| Set C | EXP-20261022-GB-1, confirmatory; asks the EPR question left unresolved on sets A and B | Set C (120 datasets, 119 scored) | No dataset or study used before: the 71 datasets used before, in 43 studies, were excluded with every dataset of those studies, and set C takes one dataset per study | None through these datasets; the hypothesis is not blind to the first set A experiment, whose EPR result it follows and whose spread was used to plan its size, on other datasets. |
| All methods | EXP-20261202-GB-1, confirmatory | Sets A and B (40 datasets scored, 39 in the complete-case analysis) | Ten of the 28 methods had prior scores on these datasets (grnboost2_cistarget on just two of the 40). A search of the records found no prior scores for the other 18. | The comparison was non-blind for the ten previously scored methods. The records identify prior scores by method. Sets A and B share studies and have been used in earlier experiments. |

**Supplementary Table 2.** All declared comparisons of the motif experiments on sets A and B. Each cell gives the mean paired difference, first minus second model [95% interval]; p_Holm in the direction of the estimate (the other direction’s p_Holm is 1 in every cell); and the verdict. Holm adjustment covers the directed hypotheses of each run, metric and arm. The primary family is AUPRC ratio, auto. The two set A experiments share their datasets. The script-generated table of every declared comparison, metric and arm is in the code archive; the cells here are copied from it.

| **Experiment** | **Comparison (first − second)** | **n** | **AUPRC ratio, auto** | **AUPRC ratio, baseline** | **EPR, auto** | **EPR, baseline** |
|---|---|---|---|---|---|---|
| Set A (1) | pearson_motif − pearson_signed | 20 | +0.182 [+0.138, +0.227]; 1.36e-07; first higher | +0.184 [+0.143, +0.225]; 2.91e-08; first higher | +0.120 [−0.046, +0.286]; 0.219; unresolved | +0.152 [−0.014, +0.318]; 0.105; unresolved |
| Set A (1) | pearson_motif − motif_prior | 20 | +0.155 [+0.077, +0.234]; 0.000826; first higher | +0.152 [+0.076, +0.228]; 0.000733; first higher | +0.839 [+0.495, +1.184]; 0.000127; first higher | +0.823 [+0.491, +1.154]; 0.000105; first higher |
| Set A (2) | grnboost2_motif − grnboost2 | 20 | +0.130 [+0.108, +0.153]; 3.63e-10; first higher | +0.129 [+0.110, +0.149]; 4.8e-11; first higher | +0.606 [+0.473, +0.739]; 2.17e-08; first higher | +0.548 [+0.422, +0.673]; 4.41e-08; first higher |
| Set A (2) | regdiffusion_motif − regdiffusion | 19 | +0.184 [+0.132, +0.237]; 1.18e-06; first higher | +0.187 [+0.138, +0.236]; 3.7e-07; first higher | −0.003 [−0.197, +0.191]; 1; unresolved | +0.006 [−0.201, +0.214]; 1; unresolved |
| Set B | pearson_motif − pearson_signed | 20 | +0.203 [+0.147, +0.259]; 1.62e-06; first higher | +0.197 [+0.149, +0.245]; 2.63e-07; first higher | +0.104 [−0.095, +0.303]; 1; unresolved | +0.157 [−0.008, +0.322]; 0.216; unresolved |
| Set B | grnboost2_motif − grnboost2 | 20 | +0.146 [+0.119, +0.173]; 3.25e-09; first higher | +0.140 [+0.114, +0.167]; 4.08e-09; first higher | +0.544 [+0.405, +0.684]; 6e-07; first higher | +0.523 [+0.407, +0.639]; 6.74e-08; first higher |
| Set B | regdiffusion_motif − regdiffusion | 20 | +0.234 [+0.172, +0.296]; 9.06e-07; first higher | +0.218 [+0.158, +0.278]; 1.3e-06; first higher | +0.068 [−0.162, +0.297]; 1; unresolved | +0.082 [−0.158, +0.322]; 1; unresolved |
| Set B | grnboost2 − pearson_signed | 20 | −0.262 [−0.363, −0.161]; 0.000109; second higher | −0.230 [−0.330, −0.130]; 0.000411; second higher | −0.981 [−1.297, −0.665]; 1.44e-05; second higher | −0.843 [−1.134, −0.553]; 3.46e-05; second higher |
| Set B | regdiffusion − pearson_signed | 20 | +0.046 [−0.041, +0.133]; 0.854; unresolved | +0.061 [−0.023, +0.144]; 0.439; unresolved | +0.359 [+0.034, +0.683]; 0.128; unresolved | +0.430 [+0.095, +0.764]; 0.0582; unresolved |

**Supplementary Table 3.** Reruns of the six experiments.

| **Experiment** | **Rerun** | **Outcome** |
|---|---|---|
| Set A (1) | An earlier Linux rerun was different under its exact-match rule; a later Linux rerun followed | Equivalence rule met |
| Set A (2) | Cluster, 2026-10-10 | Both primaries match at rtol 1e-9; every non-timing row field identical |
| Set B | Cluster, 2026-10-10 | Three primaries match; 1 of 1,860 row fields differs (the warning count of one dataset, 4 in the original and 3 in the rerun), so the tool’s overall verdict is "different" |
| Baseline | An earlier cluster rerun (2026-10-15) matched both primaries but was different under its registered row check, on timing fields only; a later cluster rerun of the same code (2026-11-08) followed | Equivalence rule met: same 60 tasks, same n, direction and Holm decision on the 6 declared comparisons; both primaries print the same mean as the committed ones (+0.0890 and +0.0228) |
| Set C | Cluster, 2026-11-08 | Equivalence rule met: same 120 registered tasks, same 119 scored tasks, same sole unscored task, same n, direction and Holm decision on the 4 declared comparisons; the per-dataset primary EPR lift, rerun minus committed, has mean 0 (n = 119; every per-dataset difference is exactly 0, so the TOST at the margin ±0.02 registered before the rerun gives a degenerate p = 0) and the primary mean is +0.149 in both |
| All methods (EXP-20261202-GB-1) | Independent second author | 1,512 of 1,512 pair decisions identical. |

**Supplementary Table 4.**
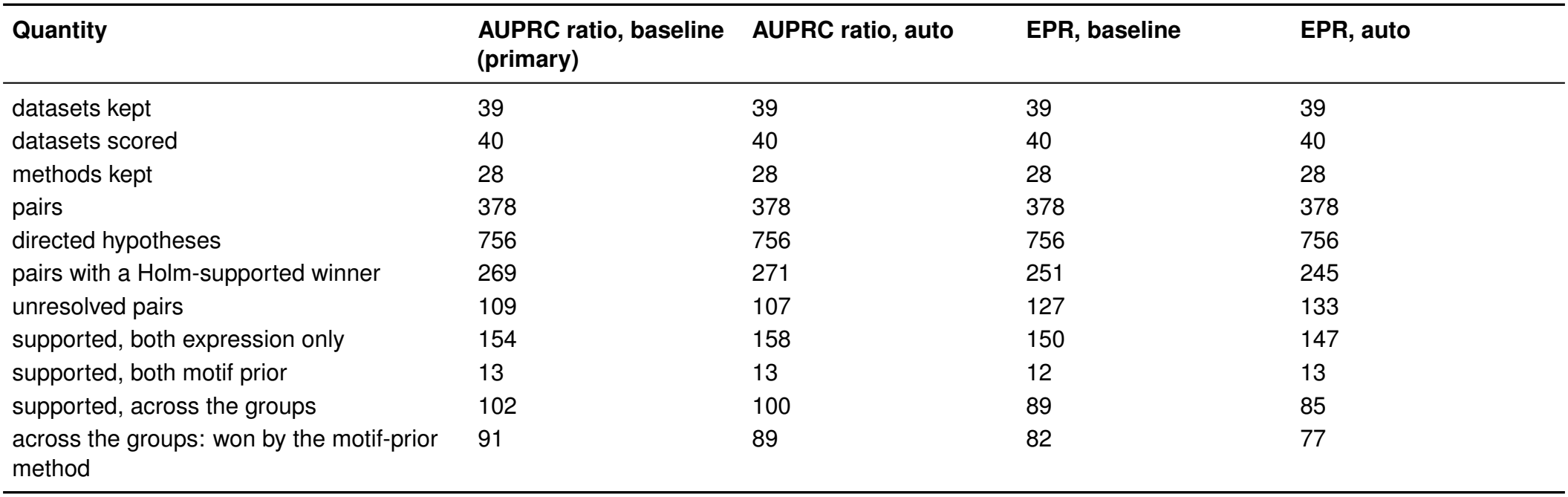
The pairwise comparison of the four endpoint families of EXP-20261202-GB-1. Each family has its own Holm adjustment over all its directed hypotheses, at *α* = 0.05, paired *t* over datasets; the datasets are treated as independent units, which they are not entirely. The first family is the primary one. The last four rows split the supported pairs by the group of the two methods and count, across the groups, those won by the motif-prior method; the split is descriptive. Unresolved is not equivalence, and the supported winners are pairwise, not a total order.

| **Quantity** | **AUPRC ratio, baseline (primary)** | **AUPRC ratio, auto** | **EPR, baseline** | **EPR, auto** |
|---|---|---|---|---|
| datasets kept | 39 | 39 | 39 | 39 |
| datasets scored | 40 | 40 | 40 | 40 |
| methods kept | 28 | 28 | 28 | 28 |
| pairs | 378 | 378 | 378 | 378 |
| directed hypotheses | 756 | 756 | 756 | 756 |
| pairs with a Holm-supported winner | 269 | 271 | 251 | 245 |
| unresolved pairs | 109 | 107 | 127 | 133 |
| supported, both expression only | 154 | 158 | 150 | 147 |
| supported, both motif prior | 13 | 13 | 12 | 13 |
| supported, across the groups | 102 | 100 | 89 | 85 |
| across the groups: won by the motif-prior method | 91 | 89 | 82 | 77 |

**Supplementary Table 5.** The three secondary endpoint families of EXP-20261202-GB-1. Each is its own Holm family of 378 pairs and 756 directed hypotheses on the same 39 datasets and 28 methods. Mean over datasets, then wins, losses and unresolved pairs (unres.) among the other 27 methods, as in Table 2. Secondary results never replace the primary family, and the auto-arm families share data with the baseline ones wherever the selector kept the baseline pipeline, so they are not separate evidence. Means that are equal at the printed precision (for example 2.737 for `pearson_cistarget` and `regdiffusion_motif` in the EPR on the baseline arm) are not identical scores and are not ties.

| **Method** | **AUPRC ratio, auto** |  |  |  | **EPR, baseline** |  |  |  | **EPR, auto** |  |  |  |
|  | **mean** | **wins** | **losses** | **unres.** | **mean** | **wins** | **losses** | **unres.** | **mean** | **wins** | **losses** | **unres.** |
|---|---|---|---|---|---|---|---|---|---|---|---|---|
| regdiffusion_motif | 1.630 | 25 | 0 | 2 | 2.737 | 24 | 0 | 3 | 2.754 | 24 | 0 | 3 |
| pearson_motif | 1.549 | 24 | 0 | 3 | 2.390 | 15 | 2 | 10 | 2.361 | 13 | 2 | 12 |
| mutual_info | 1.482 | 15 | 0 | 12 | 2.221 | 10 | 3 | 14 | 2.248 | 11 | 3 | 13 |
| pearson_cistarget | 1.448 | 18 | 2 | 7 | 2.737 | 25 | 0 | 2 | 2.744 | 25 | 0 | 2 |
| regdiffusion | 1.430 | 15 | 1 | 11 | 2.697 | 23 | 0 | 4 | 2.788 | 23 | 0 | 4 |
| community | 1.401 | 14 | 2 | 11 | 2.245 | 12 | 3 | 12 | 2.242 | 12 | 3 | 12 |
| motif_prior | 1.385 | 13 | 2 | 12 | 1.600 | 5 | 11 | 11 | 1.601 | 5 | 12 | 10 |
| spearman_signed | 1.387 | 13 | 2 | 12 | 2.168 | 10 | 3 | 14 | 2.196 | 10 | 3 | 14 |
| propr_rho | 1.385 | 12 | 3 | 12 | 2.239 | 12 | 3 | 12 | 2.277 | 12 | 3 | 12 |
| pearson_signed | 1.369 | 12 | 3 | 12 | 2.190 | 12 | 3 | 12 | 2.235 | 12 | 3 | 12 |
| bicor | 1.364 | 12 | 3 | 12 | 2.163 | 12 | 4 | 11 | 2.193 | 12 | 3 | 12 |
| pcnet | 1.361 | 6 | 2 | 19 | 2.067 | 5 | 3 | 19 | 2.136 | 6 | 2 | 19 |
| wgcna_tom | 1.355 | 10 | 3 | 14 | 1.982 | 7 | 4 | 16 | 2.056 | 7 | 3 | 17 |
| clr | 1.330 | 12 | 4 | 11 | 2.015 | 11 | 4 | 12 | 2.039 | 11 | 3 | 13 |
| mrnet | 1.278 | 11 | 7 | 9 | 2.033 | 10 | 3 | 14 | 2.057 | 9 | 3 | 15 |
| grnboost2_motif | 1.258 | 12 | 7 | 8 | 1.929 | 11 | 5 | 11 | 1.904 | 10 | 5 | 12 |
| grnboost2_cistarget | 1.221 | 10 | 13 | 4 | 2.374 | 14 | 1 | 12 | 2.316 | 13 | 2 | 12 |
| genie3 | 1.166 | 5 | 16 | 6 | 1.162 | 1 | 22 | 4 | 1.178 | 0 | 22 | 5 |
| gradient_boosting | 1.161 | 5 | 16 | 6 | 1.257 | 1 | 21 | 5 | 1.251 | 1 | 20 | 6 |
| random_forest | 1.161 | 5 | 16 | 6 | 1.139 | 1 | 23 | 3 | 1.152 | 0 | 22 | 5 |
| extra_trees | 1.156 | 5 | 16 | 6 | 1.032 | 0 | 26 | 1 | 1.064 | 0 | 24 | 3 |
| ppcor | 1.160 | 4 | 14 | 9 | 1.536 | 5 | 15 | 7 | 1.602 | 4 | 12 | 11 |
| lasso | 1.135 | 4 | 17 | 6 | 1.591 | 5 | 14 | 8 | 1.607 | 6 | 14 | 7 |
| grnboost2 | 1.121 | 4 | 21 | 2 | 1.360 | 2 | 16 | 9 | 1.336 | 1 | 19 | 7 |
| tigress | 1.094 | 3 | 24 | 0 | 1.529 | 5 | 15 | 7 | 1.539 | 6 | 15 | 6 |
| bbsr | 1.065 | 1 | 25 | 1 | 1.812 | 9 | 9 | 9 | 1.798 | 8 | 9 | 10 |
| aracne_dpi | 1.046 | 1 | 25 | 1 | 1.438 | 4 | 16 | 7 | 1.456 | 4 | 16 | 7 |
| aracne3 | 1.028 | 0 | 27 | 0 | 1.216 | 0 | 22 | 5 | 1.205 | 0 | 22 | 5 |

**Supplementary Table 6.**
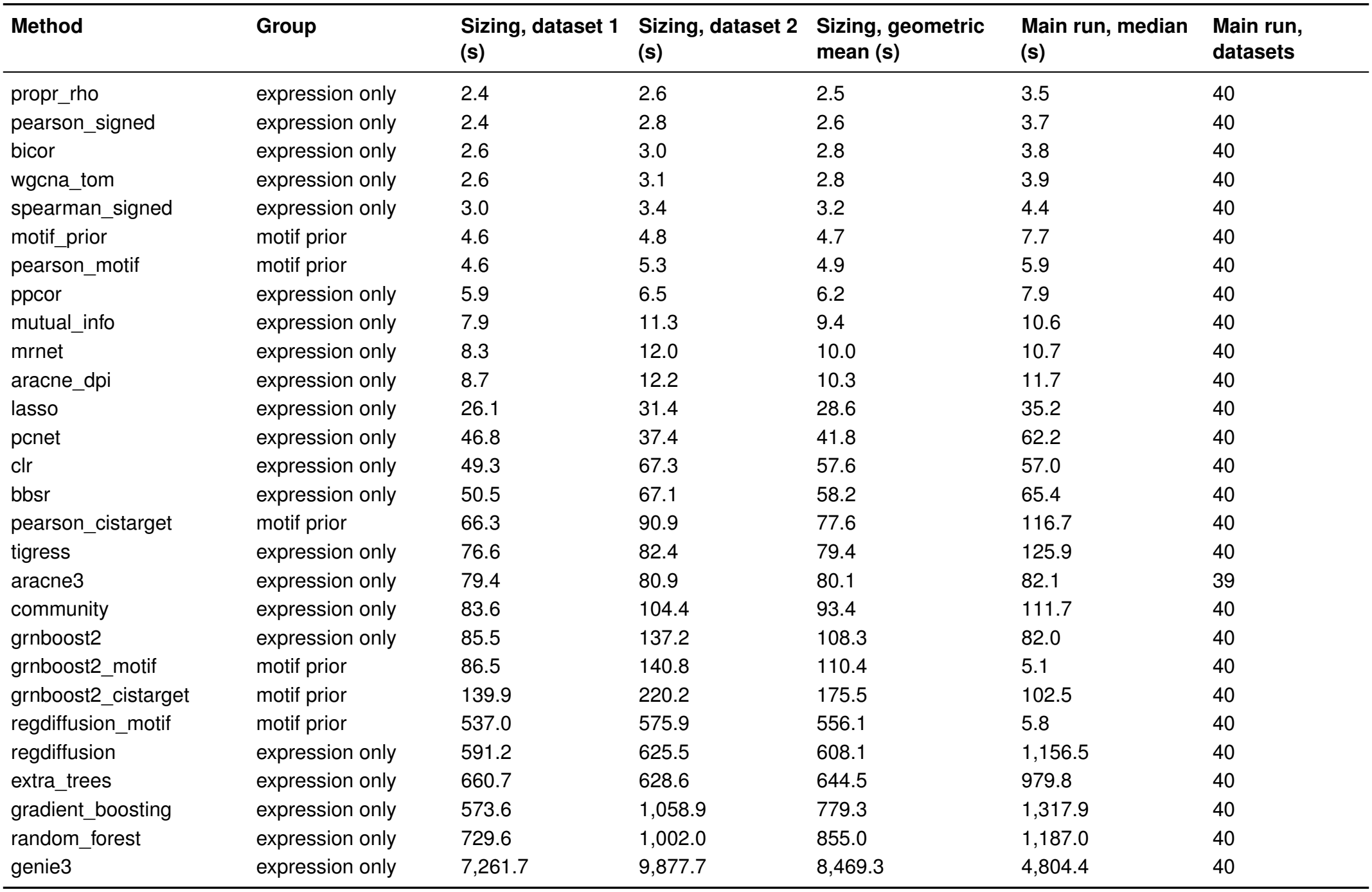
Seconds of each method of EXP-20261202-GB-1. Both arms summed. Sizing: each method alone on one CPU on the two sizing datasets `10x-3-v2__mus-musculus__spinal-cord__989a76f9` and `cel-seq2__homo-sapiens__left-main-bronchus__03da97e9`, which are outside sets A and B (step one of the record); the geometric mean of the two runs (n = 2). Main run: median over the datasets scored, as run, with eight datasets sharing eight CPUs, on a different computer; a combined method’s seconds there exclude the inference of its base method. Descriptive, never tested, and no order of methods by main-run seconds is stated. Rows are ordered by the sizing geometric mean.

**Supplementary Table 7a.**
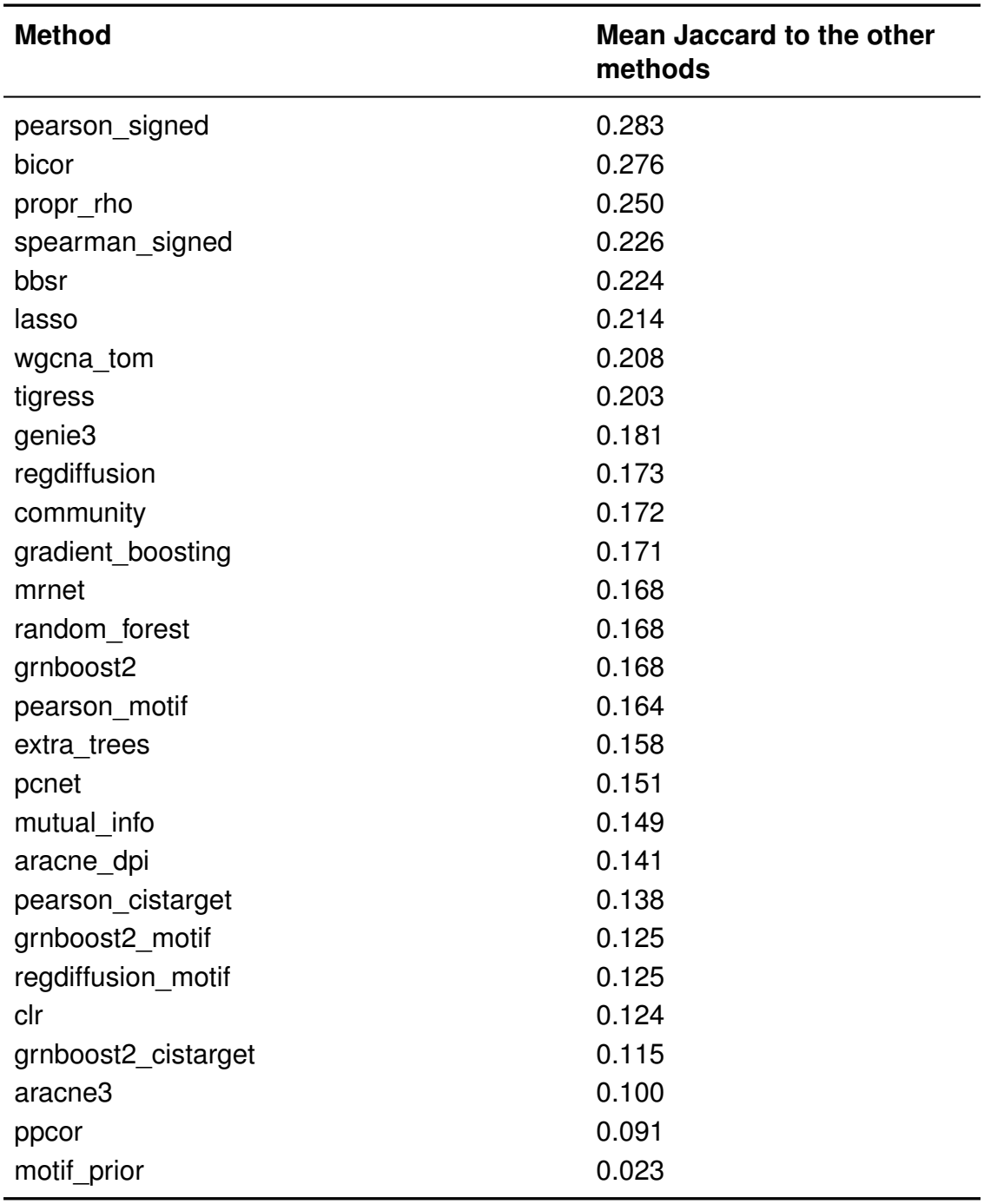
Similarity of the networks of EXP-20261202-GB-1. The value is the Jaccard index of the top 1,000 edges of every two methods (directed regulator-target pairs, sign ignored), baseline arm, mean over the datasets on which the pair is defined. Here, for each method, the mean over the other 27 methods. Descriptive, never tested and outside every family. Counts over both arms: missing lists: 2; short lists: 31; tie lists: 308; empty pairs: 0. On the baseline arm the counts are 1 missing list, 17 short lists and 149 tie lists. A tie list is a list whose 1,000th and 1,001st edge have equal weights, so that the choice of its top 1,000 edges follows the order of the saved list; a short list holds fewer than 1,000 edges and uses all of them (all short lists are of aracne3, with from 40 to 998 edges); the missing list is of aracne3 on the dataset left out of the families. Median over the 378 pairs of the mean Jaccard: 0.1431.

| **Method** | **Mean Jaccard to the other methods** |
|---|---|
| pearson_signed | 0.283 |
| bicor | 0.276 |
| propr_rho | 0.250 |
| spearman_signed | 0.226 |
| bbsr | 0.224 |
| lasso | 0.214 |
| wgcna_tom | 0.208 |
| tigress | 0.203 |
| genie3 | 0.181 |
| regdiffusion | 0.173 |
| community | 0.172 |
| gradient_boosting | 0.171 |
| mrnet | 0.168 |
| random_forest | 0.168 |
| grnboost2 | 0.168 |
| pearson_motif | 0.164 |
| extra_trees | 0.158 |
| pcnet | 0.151 |
| mutual_info | 0.149 |
| aracne_dpi | 0.141 |
| pearson_cistarget | 0.138 |
| grnboost2_motif | 0.125 |
| regdiffusion_motif | 0.125 |
| clr | 0.124 |
| grnboost2_cistarget | 0.115 |
| aracne3 | 0.100 |
| ppcor | 0.091 |
| motif_prior | 0.023 |

**Supplementary Table 7b.** The ten most similar pairs of methods of EXP-20261202-GB-1. Mean Jaccard index of the top 1,000 edges, baseline arm; descriptive and untested.

| **method A** | **method B** | **mean Jaccard** | **datasets** |
|---|---|---|---|
| bicor | pearson_signed | 0.929 | 40 |
| genie3 | random_forest | 0.680 | 40 |
| pearson_signed | propr_rho | 0.669 | 40 |
| bicor | propr_rho | 0.637 | 40 |
| extra_trees | genie3 | 0.553 | 40 |
| pearson_signed | wgcna_tom | 0.526 | 40 |
| pearson_signed | spearman_signed | 0.517 | 40 |
| bicor | spearman_signed | 0.511 | 40 |
| bicor | wgcna_tom | 0.505 | 40 |
| extra_trees | random_forest | 0.496 | 40 |

**Supplementary Table 7c.**
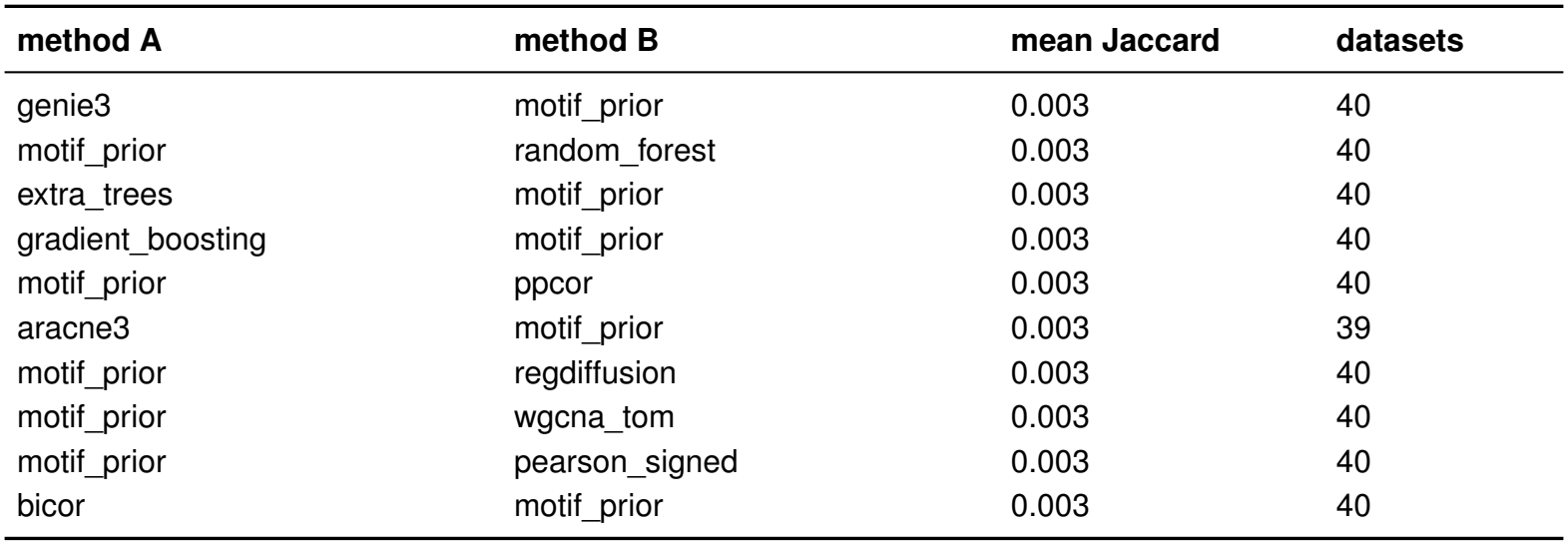
The ten least similar pairs of methods of EXP-20261202-GB-1. Mean Jaccard index of the top 1,000 edges, baseline arm; descriptive and untested. All ten involve motif_prior, which has 40 tie lists on this arm (Supplementary Table 7a).

| **method A** | **method B** | **mean Jaccard** | **datasets** |
|---|---|---|---|
| genie3 | motif_prior | 0.003 | 40 |
| motif_prior | random_forest | 0.003 | 40 |
| extra_trees | motif_prior | 0.003 | 40 |
| gradient_boosting | motif_prior | 0.003 | 40 |
| motif_prior | ppcor | 0.003 | 40 |
| aracne3 | motif_prior | 0.003 | 39 |
| motif_prior | regdiffusion | 0.003 | 40 |
| motif_prior | wgcna_tom | 0.003 | 40 |
| motif_prior | pearson_signed | 0.003 | 40 |
| bicor | motif_prior | 0.003 | 40 |

**Supplementary Table 8.** Three checks declared before any table was built from the rows of EXP-20261202-GB-1. Each repeats the same comparison on a transformed copy of the primary table. They are exploratory, not reproduced and not a claim: they replace and relabel no registered decision, and the status above covers the four registered families only. Units are the datasets, or the organism-and-tissue groups of the second check; the last columns count the pairs whose decision differs from the registered one.

| **Check** | **units** | **supported pairs (exploratory)** | **supported pairs (registered)** | **registered decisions that become unresolved** | **unresolved pairs that gain a winner** | **winners flipped** |
|---|---|---|---|---|---|---|
| failure as random | 40 | 271 | 269 | 0 | 2 | 0 |
| one unit per group | 28 | 258 | 269 | 11 | 0 | 0 |
| log | 39 | 268 | 269 | 3 | 2 | 0 |

**Supplementary Figure 1.**
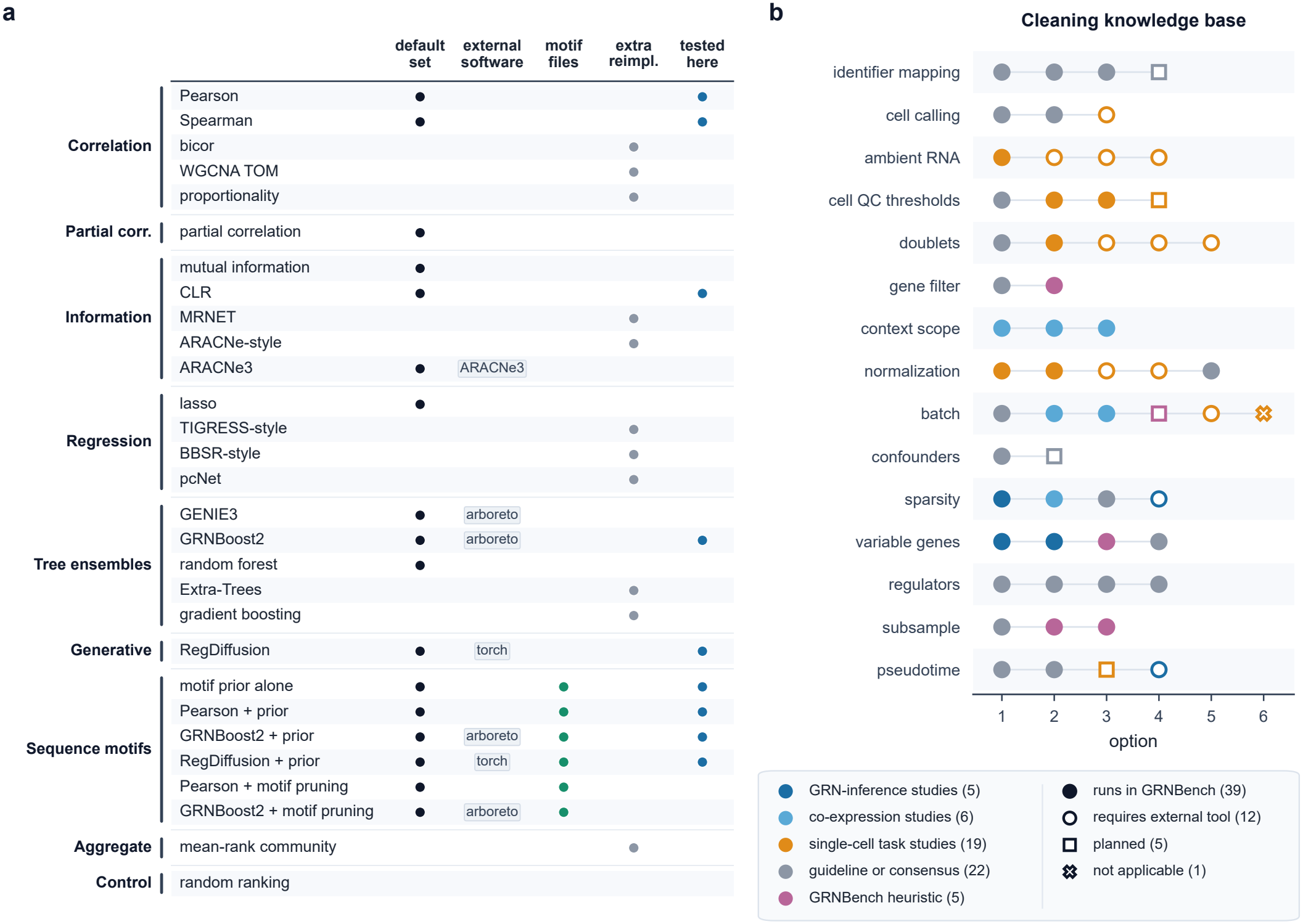
Inference methods and cleaning choices integrated in GRNBench. **a**, The 29 built-in methods by family: membership of the default set, external software required, use of cis-regulatory motif files, reimplementation from the publication as an extra method, and whether the method was scored in one of the five earlier pre-registered experiments (including the co-expression endpoint of the baseline experiment; all 28 built-in methods were scored in the comparison of all built-in methods, Fig. 3). **b**, The knowledge base: 15 cleaning decisions with their 57 options, colored by the level of evidence behind each option; the marker shows whether the option runs in GRNBench, requires an external tool, is planned or is not applicable. Numbers in parentheses count options.

**Supplementary Figure 2.**
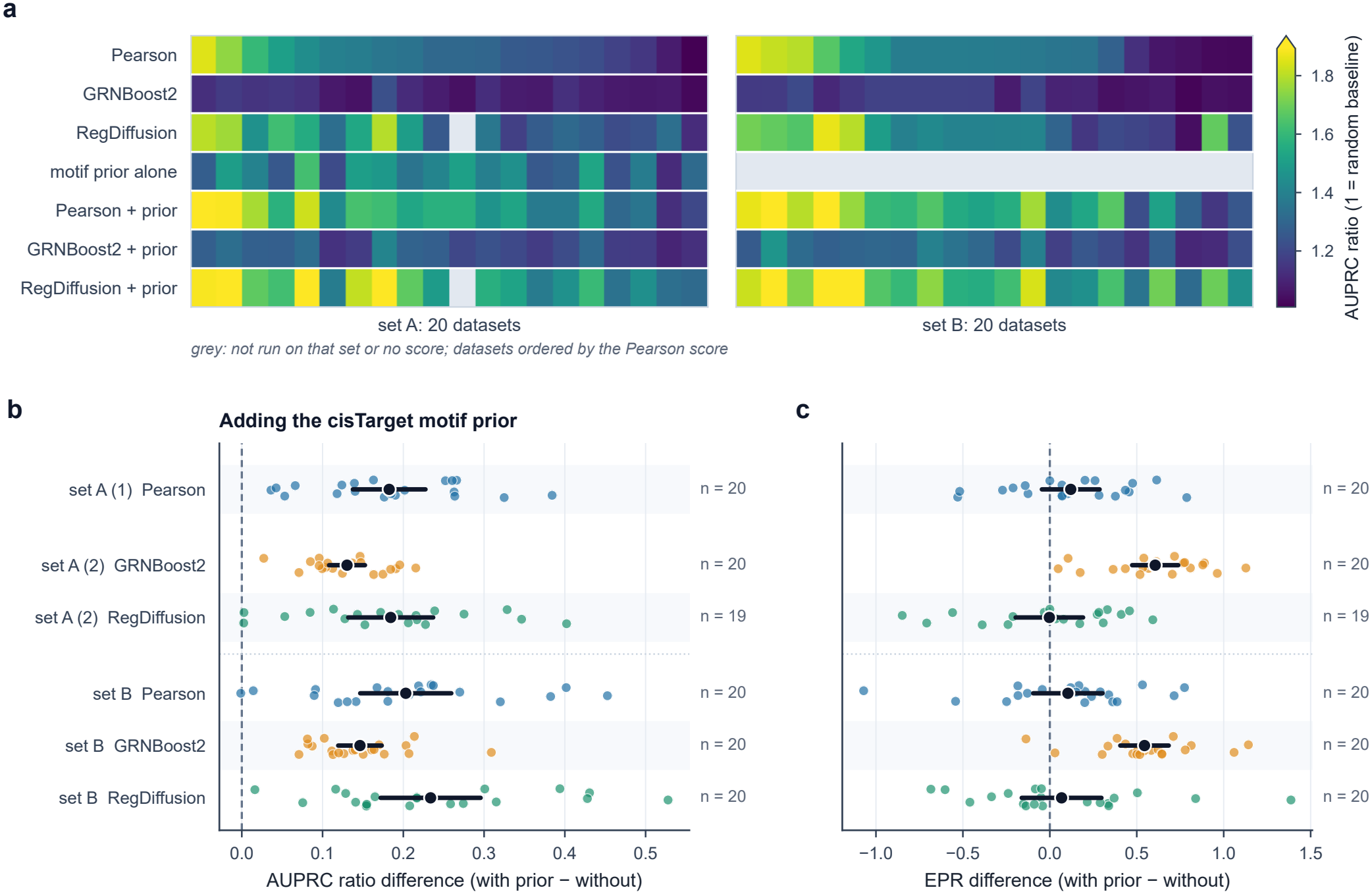
Reference agreement and motif-prior comparisons on sets A and B. **a**, AUPRC ratio per dataset with reference-screened preprocessing. The two set A experiments used the same datasets, with different preprocessed data for four of them. Datasets are ordered within each set by their Pearson score. **b**,**c**, Paired differences with the prior in AUPRC ratio (**b**) and EPR (**c**). Points are datasets, and black markers show the mean and per-comparison 95% interval. See Supplementary Table 2 for the registered tests.

